# A graph-connectivity framework for haplotype blocking in crop populations

**DOI:** 10.64898/2026.12.09.772776

**Authors:** Jingyang Tong, Meredith McNeil, Asif Ahmed, Eric Dinglasan, Jinguang Tong, Rutwik Barmukh, Toyin Abdulsalam, Scott Sydenham, Bertus Jacobs, Will Shaffer, Zane Carter, Dan Liu, Rajeev Varshney, Shannon Dillon, Lee Hickey, Victor Papin

**Author notes:** Correspondence: Lee Hickey; Victor Papin.

## Abstract

Haplotype blocks (haploblocks) can capture multi-locus allelic combinations and joint effects that individual single-nucleotide polymorphisms (SNPs) may miss. Haploblock definition determines which genetic effects are combined and which regions and parents are prioritised for breeding, yet how different blocking methods influence these breeding decisions remains poorly understood. We developed a novel linkage disequilibrium (LD)-based graph-connectivity method (hereafter, the graph method) for haploblock definition and compared it with the conventional Gabriel and contiguous LD-threshold methods across three contrasting crop populations: a wheat diversity panel (*n* = 583), a resequenced chickpea diversity panel (*n* = 300), and a large commercial wheat breeding population (*n* = 15,467). These populations differed in genome structure, LD decay, genotyping platform, marker density, and the breeding traits evaluated, including disease resistance, yield, and quality. We compared the methods for computational efficiency, haploblock architecture, haplotype-based mapping and colocalisation with known functional genes, genomic predictive ability, and predicted genetic gain in breeding simulations. The three blocking methods produced substantially different genome-wide block structures and haplotype representations. By connecting informative local LD relationships, including those between nonconsecutive markers, the graph method reduced block fragmentation and generated, on average, larger multi-SNP blocks at matched LD thresholds. The graph method accommodated contrasting LD structures through flexible parameter settings while remaining computationally efficient with high-density resequencing data. The graph method also identified additional high-variance blocks overlapping known functional genes that were not detected by the conventional methods. Graph-derived haplotypes were competitive in genomic prediction, with performance depending on the LD threshold, trait, and prediction model. In breeding simulations, graph-based selection supported higher predicted genetic gain under targeted haplotype-based parent selection. Together, these results support the graph method as a flexible, scalable alternative for haplotype discovery and use in breeding across diverse crop populations. The graph method is now available in HapSelect v2.0.0.

## 1. Introduction

Nearby loci that tend to be inherited together can be grouped into haploblocks, within which haplotypes represent different allele combinations in a population. Compared with an individual biallelic single-nucleotide polymorphism (SNP), a haplotype can distinguish among multiple genetic backgrounds at a locus and may better represent quantitative trait loci (QTL) with multiple functional alleles [1]. Haplotype-based models may also capture effects that are incompletely represented by individual markers, including local epistatic interactions under suitable model assumptions [2]. In crop research, these properties can help distinguish genetic variation at trait-associated loci and identify useful allele combinations for breeding [1,3]. Tracking favourable haplotypes can also facilitate the monitoring of useful chromosome segments during introgression, rather than relying on isolated marker alleles [3,4]. These benefits have encouraged the use of haplotypes in association mapping and genomic prediction, thereby facilitating the selection of favourable chromosome segments. Their use has expanded with the availability of high-density genotyping and large-scale sequencing datasets, where extensive linkage disequilibrium (LD) can distribute genetic signals across correlated markers and complicate single-SNP interpretation [5]. This growing interest is reflected in recent applications of haplotype analysis to identify breeding-relevant variation in chickpea and wheat, as well as to trace domestication and gene flow in barley [4,6,7]. However, improvements over SNP-based approaches are not consistent across traits and prediction models [8,9], and no single haplotype-blocking strategy performs best across all datasets [8]. Haploblock definition therefore remains a methodological consideration rather than a standardised procedure.

Haploblocks can be defined using fixed physical windows, fixed numbers of consecutive markers, or population-specific patterns of LD [9]. Fixed windows are straightforward to implement but do not explicitly accommodate local variation in LD. In contrast, LD-based approaches use observed allelic associations to statistically define linked marker regions that may better reflect the population’s recombination history and the tendency of linked alleles to be inherited together, providing a population-genetics basis for block definition [8]. Several widely used rules originated in human genetics. For example, the Gabriel method uses confidence intervals for *D*′ to identify regions with strong LD, whereas the four-gamete approach uses the occurrence of all four two-locus haplotypes as evidence consistent with historical recombination [10,11]. The solid-spine approach requires strong LD between the boundary markers and intervening markers, without requiring strong LD among all internal marker pairs [12]. Contiguous linear LD-threshold methods extend blocks along the chromosome according to predefined LD criteria, sometimes allowing a limited number of markers that fail the threshold [13]. Other approaches, such as HaploBlocker, identify subgroup-specific blocks from shared marker sequences rather than defining the same blocks across the whole population [14]. These approaches differ in their boundary rules, marker membership and LD metrics, and can produce different haploblock structures in the same population. *D*′ is informative about historical recombination but can be overestimated for rare alleles in small samples. In contrast, the *r*² measure reflects allelic correlation and marker-tagging ability [15]. Sample size and allele frequencies should be considered alongside marker density when comparing blocking methods. Most were also developed for the dense, evenly spaced coverage of human genomic data, and how they behave under the lower-density, often uneven coverage of crop breeding-oriented genotyping platforms is not well characterised [16].

Once haploblocks are defined, haplotype information can be used for association mapping, genomic prediction and parental selection. Genetic effects can be quantified either through local genomic estimated breeding values (local GEBV), which aggregate marker effects within a genomic region [5], or by directly fitting haplotypes as multi-allelic predictors. These regional or haplotype-specific effects can then be used for association mapping, the identification of favourable haplotypes, and breeding applications. In particular, such estimates also inform optimal haplotype stacking (OHS), which selects complementary parents according to the favourable chromosome segments they collectively carry rather than solely according to their individual whole-genome breeding values [17,18]. Because these estimates feed directly into breeding decisions, from identifying candidate blocks and favourable haplotypes to selecting complementary parents through OHS, the algorithm used to define blocks is not a neutral preprocessing choice, and it could propagate through local GEBV into the inferences and selections that depend on them. Yet how much local GEBV, and the breeding conclusions drawn from it, actually change under different blocking algorithms has not been quantified. For genomic prediction, Weber et al. [8] compared multiple haplotype-blocking strategies in crop genotyping datasets, and they found that, although haplotype-based models outperformed single-SNP approaches in terms of genomic prediction accuracy, differences among haplotype-blocking methods were generally small and context-dependent. Nevertheless, an integrated comparison carrying block definition through downstream genetic analysis and breeding decisions is still lacking.

Graph-based representation of LD is a promising basis for haploblock definition because it treats markers as nodes and LD relationships as edges, allowing the joint connectivity structure among markers to be considered rather than relying primarily on marker order or adjacent pairwise relationships. This is particularly useful in regions where informative LD extends across nonconsecutive markers or where LD patterns are heterogeneous, conditions under which conventional approaches may fragment blocks or depend strongly on predefined thresholds and contiguity rules. By identifying sets of directly and indirectly connected markers and then projecting them onto genomic positions, graph connectivity can generate variable-sized blocks that better reflect local LD structure while reducing dependence on fixed windows. Although graph-based LD representations have been explored in human genomic data [19], their use for haploblock definition in crop populations with contrasting marker densities and LD architectures remains unexplored. With whole-genome sequencing (WGS) data increasingly available in crop research [6], comparisons of blocking methods should include both SNP-chip and resequencing datasets.

Here, we developed a novel LD-based graph-connectivity method and benchmarked it against two established approaches, the Gabriel method and a linear LD-threshold method, in three contrasting crop populations: an Australian wheat diversity panel (OzWheat; *n* = 583), a resequenced chickpea diversity panel (chickpea reference set; *n* = 300), and a large commercial wheat breeding population from LongReach Plant Breeders (LRPB; *n* = 15,467). These populations differ in genome structure, LD decay, genotyping platform, marker density, and population history, and span case studies in disease resistance, yield, and grain quality. The objectives were to (1) develop a graph-connectivity method that can be applied across different genotypic datasets, marker densities, and crop populations; (2) benchmark its effects on block structure against conventional blocking methods; and (3) evaluate how block definition propagates to haplotype effect estimation and downstream genetic and breeding analysis, including haplotype mapping, genomic prediction, parent selection and predicted genetic gain.

## 2. Materials and methods

### 2.1. Plant materials and phenotypic data

Three contrasting crop populations were used in this study: an Australian wheat diversity panel (OzWheat; 583 accessions) described by Hyles et al. [20], a chickpea diversity panel (chickpea reference set; 300 accessions) resequenced by Varshney et al. [21], and a commercial wheat breeding population supplied by LRPB (15,467 inbred lines) (Table S1). Leaf rust (LR) and stripe rust (YR) resistance were evaluated in OzWheat [22], 100-seed weight (100SDW) and seed yield (SY) in chickpea [21], and grain protein content expressed at 11% grain moisture (GPC) in LRPB. Multi-environment best linear unbiased estimates (BLUEs), obtained by fitting a mixed model in ASReml-R 4.2 [23], were used as pseudo-phenotypes in subsequent analyses (Table S1).

### 2.2. Genotypic data and linkage disequilibrium analyses

The OzWheat dataset combined 286 Oz1 and 297 Oz2 genotypes from SNP arrays and Diversity Arrays Technology (DArT) markers following imputation and marker harmonisation. The Oz1 reference dataset integrated 40K and 90K array markers, DArT markers, and TransSNP markers [20], whereas Oz2 shared the 90K array information. Oz2 genotypes were phased and imputed against Oz1 using Beagle 5.5 [24]. Imputed variants with a dosage imputation quality score (DR^2^) of at least 0.8 were retained. The datasets were merged using common marker positions and matching reference and alternate alleles, and duplicate accession records were resolved. After filtering for minor allele frequency (MAF ≥ 0.01), 65,268 SNPs remained in the final phased OzWheat dataset. Chickpea genomic information originated from Illumina whole-genome resequencing [21]. The analysis used the publicly available MAF-filtered variant call format (VCF) file, retaining biallelic, polymorphic SNPs with a MAF of at least 0.01 across the 300 accessions, resulting in 578,777 filtered SNPs. The LRPB population was genotyped using the LRPB DArT-derived breeder’s chip. Markers without valid mapped coordinates or with a MAF below 0.01 were excluded, leaving 3,051 SNPs for subsequent analyses.

The OzWheat and chickpea VCF inputs used 0 for the reference allele and 1 for the alternate allele. For SNP-based modelling, OzWheat and chickpea genotype calls were converted from VCF format to 0/1/2 coding, whereas LRPB genotypes were already supplied in this format. In all three populations, 0 and 2 represented the two homozygous genotypes, and 1 represented heterozygotes.

LD was measured as the squared allelic-dosage correlation (*r*²) using PLINK 1.9 [25]. VCF data were processed with vcfR [26]. For the wheat LD-decay analyses, local comparisons considered up to 100 following markers, and mean *r*² was summarised in 100-kb distance bins. Curves were plotted over 0–10 Mb using locally estimated scatterplot smoothing (LOESS), separately for the A, B, and D subgenomes and for the whole genome. For chickpea, mean *r*² was summarised in 20-kb bins and smoothed by LOESS over 0–0.5 Mb.

### 2.3. Development of the LD-based graph-connectivity method

The graph method was implemented using a three-stage framework (Fig. 1). The underlying principle was to represent each SNP as a vertex and local pairwise LD relationships as edges, allowing initial block membership to be defined by graph connectivity rather than by requiring physically consecutive markers. This allowed a block to include nonconsecutive SNPs without requiring all intervening SNPs to belong to it. In brief, the procedure consisted of (1) identifying core blocks from connected SNPs in the LD graph, with parameter-controlled options for refining block membership and boundaries; (2) converting these blocks into nonoverlapping physical intervals; and (3) testing unassigned SNPs within those intervals for inclusion. Key parameters and their definitions are provided in Table S2, with population-specific settings in Table S3. Data processing was performed with vcfR [26] and data.table [27], local LD calculations were implemented in C++ using Rcpp [28], and connected components were identified with igraph [29].

**Fig. 1.**
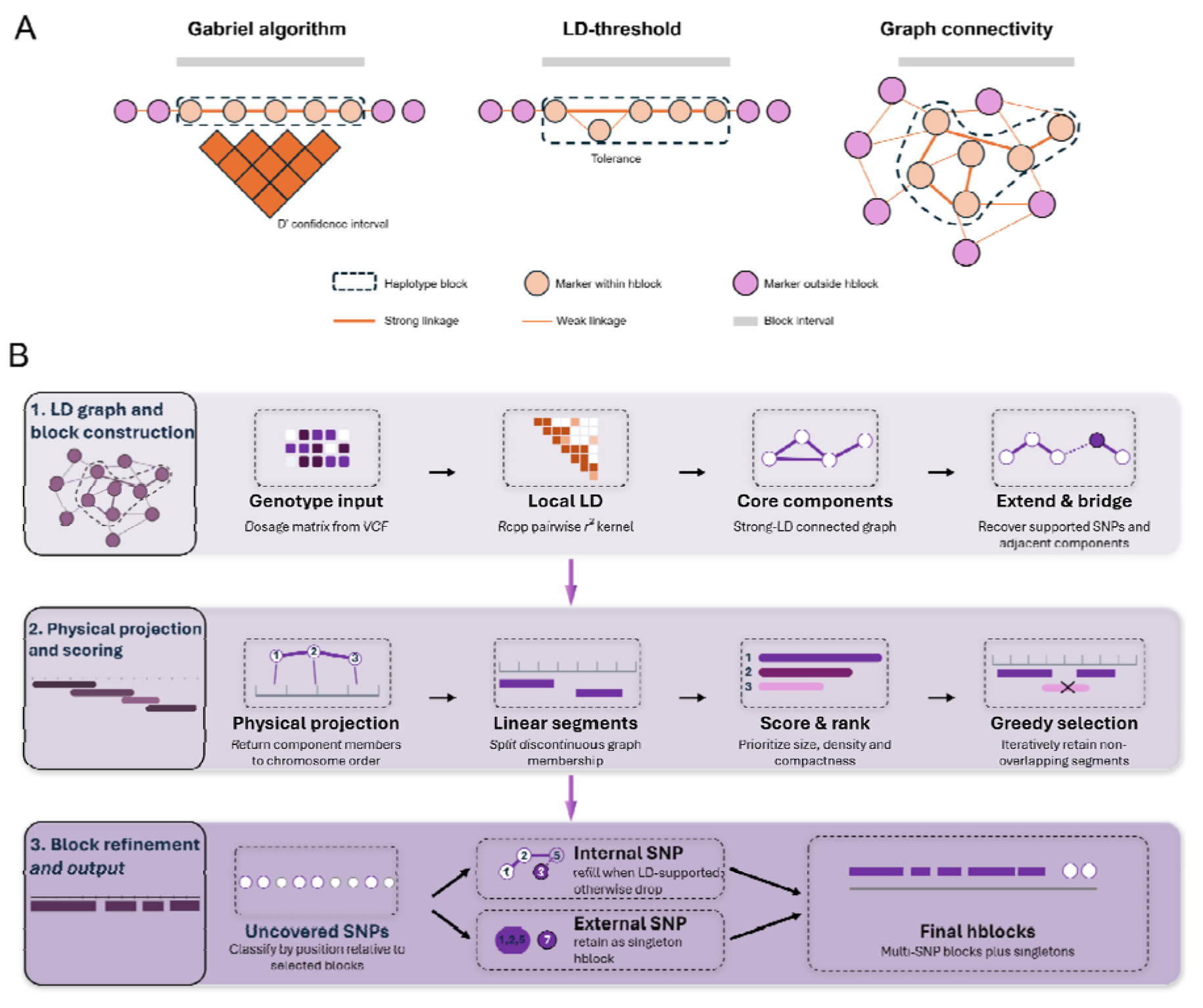
Principles of the three haplotype-blocking methods and workflow of the graph-connectivity method. (A) Schematic comparison of the Gabriel, linear LD-threshold, and graph-connectivity methods. The Gabriel method defines blocks using confidence intervals for the linkage disequilibrium (LD) statistic *D*′. The linear LD-threshold method extends blocks along the marker order subject to an LD criterion and a tolerance for markers that fail that criterion. The graph method groups markers through LD connections, including connections between nonconsecutive markers. Dashed outlines delimit blocks. Peach and pink nodes represent markers inside and outside the illustrated blocks, respectively. Orange and light orange edges indicate strong and weak LD relationships, and grey bars indicate physical block intervals. (B) Three stages of the graph method. First, local pairwise LD is calculated from genotype dosages using an Rcpp backend, connected components of the strong-LD graph are identified, and supported markers and adjacent components are recovered through extension and bridging. Second, graph membership is projected onto chromosome coordinates, discontinuous membership is divided into linear segments, and candidate segments are scored and selected to produce a nonoverlapping set. Third, uncovered SNPs are reconsidered according to their positions. Internal SNPs are restored when supported by LD and otherwise excluded, whereas external SNPs are retained as singleton blocks. The output comprises multi-SNP blocks and singletons.

In the first stage, core blocks were defined primarily from graph connectivity. Pairwise LD was calculated to identify SNP pairs exceeding the edge-storage *r*² threshold. An edge was established between SNPs when their pairwise *r*² met the core threshold and their separation in marker indices was within the specified window. Connected components containing at least two SNPs were defined as core blocks. Because block membership was determined by connectivity, not every pair of SNPs within a block was required to be directly connected by an LD edge. Optional refinement procedures allowed the incorporation of adjacent unassigned SNPs and the merging of neighbouring blocks connected by qualifying LD.

In the second stage, all graph-derived blocks were converted into candidate physical intervals. Candidate blocks were first split when the gap between consecutive block members, ordered by genomic position, exceeded the permitted marker-index gap or, when specified, the maximum physical distance. Where overlaps occurred, segments were ranked using a heuristic scoring function designed to prioritise the retention of larger groups of connected SNPs, while also favouring denser and more physically compact segments. The score was calculated as 1,000*N* + 100*D* – ln (1 + *L*), where *N* is the number of member SNPs, *D* is the density of SNPs within the segment, and *L* is its physical span in base pairs. The fixed weights of 1,000 and 100 were chosen to reflect these selection priorities. Segments were then selected using a greedy procedure, considering candidates in descending score order. Any candidate segment overlapping an already selected interval was excluded, resulting in a set of nonoverlapping physical intervals.

In the third stage, a refill procedure was applied to evaluate whether unassigned SNPs located within the selected block intervals could be incorporated into the corresponding blocks. An unassigned SNP was incorporated into a block when its pairwise *r*² with at least one existing block member met or exceeded the refill threshold. Internal SNPs that failed the refill criterion were excluded from the final haploblock catalogue. Only unassigned SNPs outside the accepted block intervals were retained as singletons.

The graph method allows LD thresholds and search parameters to be specified for each dataset. For the main block and mapping comparisons, core *r*² thresholds were set to 0.8 for wheat and to 0.4 for chickpea, based on reported differences in LD structure and marker characteristics across populations [6,30–40]. The lower threshold in chickpea was selected to account for its generally weaker LD and potential variability in marker alignment, thereby reducing excessive block fragmentation. Additional thresholds were evaluated for genomic prediction analyses to compare block construction methods across different levels of LD stringency. All parameter settings are reported in Table S3. To assess the influence of these auxiliary thresholds, the analysis was repeated in OzWheat and chickpea with the extension, bridging and refill thresholds set equal to the core threshold, while other independently specified parameters were unchanged.

### 2.4. Gabriel and linear LD-threshold methods

Gabriel blocking and contiguous linear LD thresholding were selected as reference methods because they represent two established and complementary approaches to defining LD blocks: confidence intervals for pairwise *D*′ [10] and sequential extension along the chromosome, as used in crop haplotype studies [18,22,30]. These methods provide contrasting benchmarks for evaluating the graph method while allowing block definitions to be compared within a common downstream analysis framework. To ensure a consistent and meaningful comparison with the graph method, parameter settings were selected according to the established principles of each method, with shared parameters harmonised wherever applicable.

*D*′ measures LD relative to its maximum possible value given the allele frequencies and is commonly used to assess evidence of historical recombination. Gabriel blocks were generated using PLINK 1.9 [25], implementing the confidence-interval definition of Gabriel et al. [10]. The standard PLINK thresholds were retained to preserve the conventional implementation of this method. Strong LD was classified using conventional lower and upper *D*′ confidence bounds of 0.7 and 0.98, respectively. A block required more than 95% of informative comparisons to support strong LD. SNPs not assigned to a multi-SNP interval were added as singletons.

Following previous crop studies [18,22,30], the contiguous linear LD method first identified the pair of nearby markers exhibiting the strongest LD to initiate a block. The block was then extended on each side along the chromosome by testing the LD between successive adjacent markers and the corresponding block boundary, and markers meeting the predefined *r*² threshold were added to the block [41]. A tolerance parameter (*t*) allowed up to *t* consecutive below-threshold markers to be included in the block, provided that an above-threshold marker was encountered afterwards. Once extension stopped, the procedure was repeated to identify the next block, starting with the pair of unassigned markers exhibiting the strongest LD. The process continued until no remaining marker pairs exceeded the LD threshold. To ensure consistency with the graph method, the linear-method *r*² thresholds were matched to the graph core thresholds, using 0.8 in wheat and 0.4 in chickpea. The tolerance was set empirically to one marker for OzWheat and two for chickpea and LRPB, allowing a limited number of consecutive below-threshold markers to be retained during block extension. This provides flexibility similar to the refinement and refill procedures of the graph method, which allows additional markers to be incorporated beyond the initial core-block construction, although through different LD-based criteria.

### 2.5. Computational implementation and benchmarking

Analyses were run locally in R 4.2.1 under 64-bit Windows 11 on a computer with an Intel Core i7-1265U processor (ten cores and 12 logical processors) and 32 GB of random-access memory. No graphics processing unit (GPU) acceleration was used. Computational benchmarking was performed across all three methods for each population. Each method was run three times on the same computer. Wall-clock time included input processing, LD calculation, block construction, and output generation. Memory use of R and its child processes, including PLINK, was sampled every second to obtain peak working set and peak private memory. Runtime and memory (GiB) were summarised as the mean ± standard deviation (SD) across three runs. All methods used the same hardware and monitoring procedure.

### 2.6. Characterisation of haploblocks

For all three methods, we recorded the total number of multi-SNP blocks (i.e. blocks containing at least two member SNPs) and single-SNP blocks (singletons). Subsequent metrics were calculated separately for all blocks (including singletons) and multi-SNP blocks only, to account for differences among methods in the proportion of single-SNP blocks and their potential influence on block characteristics.

Block size was characterised by the number of SNPs per block and physical-span summaries. For the graph method, SNP counts included only block members, excluding physically internal nonmember markers. Span was calculated as the last member position minus the first member position, while singleton span was zero. For the defined blocks, haplotype diversity was assessed using the number of haplotypes per block, the proportions with frequencies below 1% and 5%, the major haplotype frequency, and Shannon entropy [42]. Expected heterozygosity was calculated as one minus the sum of squared within-block haplotype frequencies and averaged across blocks. For unphased chickpea and LRPB, the same index quantified genotype-pattern diversity. These metrics described the haplotype richness and frequency distributions produced by each method within each population.

### 2.7. Haplotype encoding, local GEBV estimation, and haplotype catalogue comparison with known loci

In phased OzWheat genomic data, a haplotype was defined as an observed ordered combination of reference (0) and alternate (1) alleles across the member SNPs of a block. Each distinct haplotype observed in the population was encoded separately as 0, 1, or 2 chromosome copies per individual. For chickpea and LRPB, phase was not consistently available. Hence, distinct multi-locus patterns of 0/1/2 SNP genotypes within each block were one-hot encoded as presence (1) or absence (0) indicators and are referred to as haplotypes here.

For each trait, the local GEBV approach was implemented by calculating, for each individual and each block, the sum of SNP dosages weighted by their estimated effects, representing the predicted contribution of that block to the trait [5,30]. This approach is considered the new reference for haplotype mapping and the OHS strategy and has been applied to wheat yield [31], wheat and barley disease resistance [30,32–36], barley stay-green and root traits [37–39], and chickpea seed weight, flowering time, and plant height [6,40]. First, genome-wide SNP effects were estimated jointly using ridge-regression best linear unbiased prediction (rrBLUP) [43]. Then, the effect of each observed haplotype was calculated by summing the estimated SNP effects across the block according to its allele or genotype pattern. In OzWheat, local GEBV was calculated by weighting haplotype effects by their dosages, whereas in the unphased populations, it was the effect of the one-hot-encoded haplotype pattern carried by the individual. Local GEBV estimates (or haplotype effects) were used to distinguish favourable and unfavourable haplotypes [5,30,36]. Haplotypes with negative effects were classified as favourable for LR and YR, whereas positive effects were favourable for 100SDW, SY, and GPC. Finally, block variance was calculated as the unweighted sample variance of local GEBV across distinct observed haplotypes, incorporating both the variances of individual SNP contributions and the covariances between them [5,44].

To reduce skew and place block-variance profiles on a common scale, variances were log_10_-transformed and rescaled to 0–1 separately within each trait and method [32,37]. The relative variance contribution was calculated as 100 times a block’s variance divided by the sum of block variances in the corresponding analysis. This measure was used to prioritise candidate trait-associated blocks. The 100 highest-variance blocks were selected separately for each trait and method [30]. Blocks from different methods were considered consensus blocks when their inclusive physical intervals overlapped on the same chromosome. Catalogues contained block physical positions, SNP membership counts, haplotype counts and effects, and trait-specific variance summaries. These top-ranked haploblocks were compared with known loci. In OzWheat and chickpea, these were compared with previously reported wheat LR or YR loci [45] and chickpea seed weight or yield loci [6,21,46,47], respectively. In LRPB, the selected haploblocks were compared with previously characterised wheat GPC genes, using Chinese Spring v1.0 gene intervals retrieved from the WheatOmics database [48]. Across all three populations, colocalisation was recorded when a reported marker position fell within a haploblock or a reported QTL or gene interval overlapped it.

### 2.8. Genomic prediction and cross-validation

In parallel with haplotype mapping using the local GEBV framework, we compared the predictive ability of haplotype- and SNP-based genomic prediction models. To ensure that method comparisons were not restricted to a single LD threshold, haploblocks were defined using Gabriel, contiguous linear LD thresholding, and the graph method, with the latter two methods evaluated across LD thresholds of 0.5–0.9 for wheat and 0.4–0.9 for chickpea. Design matrices had individuals in rows and SNPs or haplotype states in columns. SNP predictors were 0/1/2 dosages; haplotype predictors were 0/1/2 dosages in OzWheat and 0/1 genotype-pattern indicators in chickpea and LRPB (Section 2.7). Haplotype effects were fitted directly in the prediction models.

In OzWheat, haplotypes with training-set frequencies of 0.5–99.5% were retained. For LRPB and chickpea, haplotype catalogues were filtered before cross-validation using minimum frequencies of 0.1% and 1%, respectively. In chickpea, 200 SNPs or blocks were selected within each training fold. SNPs were ranked by squared phenotype correlation [49], and blocks by the proportion of phenotypic variation explained by their genotype patterns, following the principle of group feature screening [50]. The fitted SNP matrices contained 65,268 predictors in OzWheat, 3,051 in LRPB and 200 in chickpea. After filtering and encoding, haplotype matrices contained 32,841–63,787, 4,940–9,134 and 615–1,175 predictors, respectively, across traits, blocking methods, thresholds and validation folds.

Genomic prediction models included rrBLUP, BayesA, BayesB, and BayesC. Bayesian models were fitted using the Bayesian Generalized Linear Regression (BGLR) package [51] with default priors and 3,000–6,000 iterations, discarding the first 1,000 as burn-in. Predictive ability was the Pearson correlation between predicted values and observed BLUEs in each validation set. For OzWheat and LRPB, individuals were assigned to five clusters using principal component analysis (PCA) followed by *k*-means clustering, and predictive ability was evaluated using leave-one-cluster-out cross-validation. For chickpea, ten repeats of random five-fold cross-validation were performed because partitioning based on PCA clusters produced uneven fold sizes in this smaller panel. The same partitions were used for all models. For chickpea, results were summarised as the mean across all 50 validation folds and the SD across the ten within-repeat means.

### 2.9. Effects of block definition on parent selection and predicted genetic gain

To test how block definition affects parent selection and predicted genetic gain, we simulated recurrent selection for YR in OzWheat under Gabriel blocking, linear LD thresholding and the graph method. For each method, we targeted all blocks (All_blocks) or the 500, 100 or 20 blocks with the highest YR block variance (Top_500, Top_100 and Top_20, respectively; Section 2.7). For each method and target set, 50 founding parents were selected by OHS [18] using a genetic algorithm. We simulated crosses with genomicSimulation v0.2.6 [52], drawing on previous wheat breeding simulations [18,32]. In each of 50 cycles, all 1,225 pairs of parents were crossed, producing 10 F_1_ progeny per cross. To mimic marker-assisted selection (MAS) for favourable haplotypes at specified regions, we selected the 50 F_1_ progeny with the lowest summed local GEBV across the target blocks as parents of the next cycle. Repeating this selection allowed favourable haplotypes to increase in frequency and potentially become fixed at the target blocks. Each simulation was repeated five times with the same founding parents. Whole-genome GEBV of progeny was used to evaluate the response to selection in each cycle. The simulations for chickpea SY and LRPB GPC used the same crossing scheme, 50-cycle duration and five-repeat design under Top_100 and Top_20, selecting the 50 progeny with the highest summed target local GEBV in each cycle.

## 3. Results

### 3.1. Blocking methods define distinct haploblock structures across crop populations, with fewer singletons under the graph method

The three crop populations differed substantially in population size and marker coverage (Table S1). LD declined over markedly different physical distances among the crop populations (Figs. S1–S3). In both wheat populations, LD persisted over megabase distances, and the D subgenome showed stronger LD than the A and B subgenomes across most of the plotted range (Figs. S1 and S3). Chickpea showed much more rapid LD decay, and the genome-wide curve reached *r*² = 0.2 at approximately 45 kb, with variation among chromosome-specific profiles (Fig. S2).

The same graph-connectivity method was used to define haploblocks in both wheat populations and the densely resequenced chickpea panel (Fig. 1). Population-specific settings accommodated the different marker densities and LD profiles (Tables S2 and S3). At the main comparison settings, the graph method generated fewer blocks and fewer singletons than the conventional Gabriel and LD-based linear extension methods in all three populations. In OzWheat, Gabriel, linear LD thresholding, and the graph method produced 19,590, 20,401, and 10,803 blocks, respectively (Fig. 2A; Table S4). Singleton counts were 12,980, 12,894, and 4,629, respectively. Mean SNP counts per block increased from 3.15 for Gabriel and 3.20 for LD thresholding to 5.64 for the graph method, while mean physical spans increased from 100.70 and 221.75 kb to 712.25 kb. Chromosome-level summaries showed that the differences were not confined to a single chromosome, with graph blocks generally containing more SNPs and spanning larger intervals (Fig. S4). The framework also supported different core thresholds among wheat subgenomes. In OzWheat, replacing the uniform threshold of 0.8 with thresholds of 0.7, 0.8, and 0.9 for A, B, and D produced closely overlapping SNP-count distributions, with changes in their shapes particularly evident in the A and D subgenomes (Fig. S5).

**Fig. 2.**
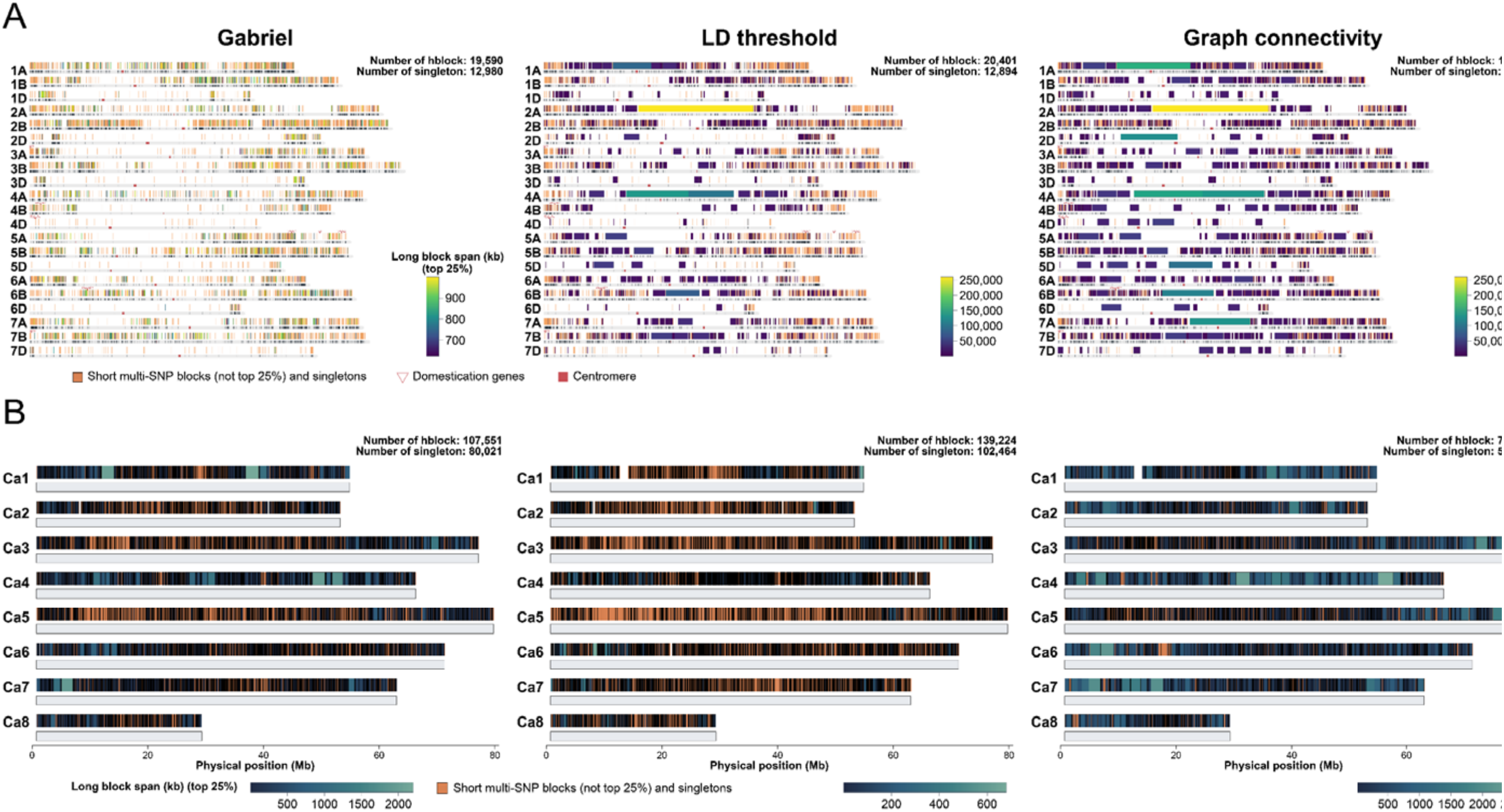
Genome-wide distributions of haploblocks defined by three methods in OzWheat and chickpea. (A) OzWheat wheat diversity population. (B) Resequenced chickpea population. Columns show the Gabriel, linear LD-threshold, and graph-connectivity methods from left to right. The LD-threshold and graph core LD thresholds are *r*² = 0.8 for OzWheat and *r*² = 0.4 for chickpea. Blocks are positioned along their respective chromosomes. Colour gradients indicate the physical spans, in kb, of multi-SNP blocks in the upper quartile of the span distribution for each method and population; orange indicates the remaining shorter multi-SNP blocks and singletons. Selected wheat domestication genes and centromere positions are marked in (A). Total output block counts, including singletons, and singleton counts are given in the upper-right corner of each panel. Mb, megabases; kb, kilobases.

In chickpea, the graph method produced 71,126 blocks, compared with 107,551 for Gabriel and 139,224 for LD thresholding (Fig. 2B; Table S5). Corresponding multi-SNP block counts were 14,221, 27,530, and 36,760. Graph blocks contained an average of 6.97 SNPs and spanned 5.59 kb, compared with 5.13 SNPs and 2.85 kb for Gabriel and 4.16 SNPs and 1.65 kb for LD thresholding. The maximum SNP count in a graph block was 22,361, and the maximum physical span was 2.58 Mb, compared with maximum spans of 2.27 Mb for Gabriel and 0.68 Mb for LD thresholding. The graph method reduced output block counts across all eight chromosomes, while Ca4 had the highest mean SNP count per block under each method (Fig. S6).

The low-density LRPB wheat dataset showed a particularly large contrast between Gabriel blocking and the two other methods (Figs. S7 and S8; Table S6). Gabriel produced 2,965 blocks, of which 2,893 were singletons and only 72 were multi-SNP blocks. LD thresholding produced 1,950 blocks, including 379 multi-SNP blocks, whereas the graph method produced 1,284 blocks, including 359 multi-SNP blocks. Mean physical spans were 90.59, 846.76, and 2,482.36 kb for Gabriel, LD thresholding, and the graph method, respectively. Comparison with the positions of wheat domestication-related genes showed that large blocks occurred around *Gpc-B1* and *VRN1* only with the graph method, consistent with the extended LD expected around loci subjected to selection. In contrast, the corresponding regions were more fragmented under Gabriel and linear LD thresholding, comprising smaller blocks or singleton markers (Fig. S7). When extension, bridging and refill thresholds were set equal to the core threshold, the graph method still produced fewer haploblocks than linear LD thresholding in OzWheat (17,280 versus 20,401) and chickpea (81,117 versus 139,224). Mean multi-SNP haploblock spans remained larger (686.73 versus 602.62 kb and 25.25 versus 6.23 kb, respectively; Table S7).

Runtime and memory use were evaluated across all three populations (Tables S4–S6). In OzWheat (*n* = 65,268 markers), the graph method was faster than LD thresholding (3.33 versus 5.68 min), whereas Gabriel was fastest (1.42 min) (Table S4). The graph method had the lowest peak private memory (1.84 GiB versus 17.35–17.36 GiB for the reference methods). In chickpea (*n* = 578,777 markers), the graph method had the shortest runtime across three repeated runs (Table S5). Mean runtime was 24.74 ± 0.81 min for the graph method, 37.79 ± 0.66 min for LD thresholding, and 244.04 ± 2.50 min for Gabriel. The graph workflow therefore required approximately 65% of the LD-threshold runtime and 10% of the Gabriel runtime under the tested settings. Peak private memory was lowest for the graph method, at 5.60 ± 0.12 GiB, compared with 18.90 ± 0.10 GiB for LD thresholding and 17.48 ± 0.001 GiB for Gabriel. Peak working set was 5.46 GiB for the graph method and 1.77–1.88 GiB for the reference methods. In LRPB (*n* = 3,051 markers), all three blocking methods completed within 1 min, reflecting its small number of SNPs (Table S6). The graph method again had the lowest peak private memory (0.95 GiB versus approximately 17.35 GiB for both reference methods), but a higher peak working set.

Block definitions also changed the size of the haplotype catalogues. At the main thresholds, the graph method resulted in 75,399 observed haplotypes in OzWheat, compared with 83,580 for Gabriel and 76,565 for LD thresholding (Tables S8–S10). In chickpea, the graph method resulted in 435,777 haplotypes, compared with 699,123 and 873,418 for Gabriel and LD thresholding (Tables S11–S13). In LRPB, the graph method resulted in 88,130 observed haplotypes, compared with 9,397 for Gabriel and 43,045 for LD thresholding (Tables S14–S16). Among multi-SNP blocks, graph blocking produced the highest mean number of haplotypes per block in OzWheat (10.7), chickpea (20), and LRPB (237.8; Table S17). In LRPB, graph blocks had the lowest mean major haplotype frequency (68.5%) and the highest mean proportions of haplotypes with frequencies below 1% (79.5%) and 5% (91.1%). Mean Shannon entropy for graph blocks was intermediate between the two reference methods in OzWheat and chickpea but highest in LRPB (1.35, compared with 1 for linear LD thresholding and 0.72 for Gabriel; Table S17).

### 3.2. The graph method identifies additional high-variance blocks overlapping known trait loci

Multi-environment data showed broad phenotypic variation across all the population-trait combinations. OzWheat rust scores varied among testing environments (Fig. S9). In chickpea, 100SDW BLUEs ranged from 11.09 to 37.82 g, whereas SY BLUEs ranged from 875.09 to 2,094.41 kg ha^−1^ (Fig. S10). LRPB GPC BLUEs were available for all 15,467 genotyped lines and averaged 12.04%, with most values concentrated around 11–13% (Fig. S11).

The distributions of haplotype effects estimated with the local GEBV framework and the resulting block variances differed among blocking methods in the tested populations (Fig. 3). Graph-derived haplotypes showed wider effect ranges across all five traits. Complete block-level summaries are provided in Tables S8–S16. Genome-wide variance profiles showed shared peaks, but the boundaries and rankings of the underlying blocks differed among methods (Fig. 4; Fig. S12). In OzWheat, all three methods placed the highest-variance LR block on chromosome 3D. The graph block spanned 588.33–598.94 Mb and contained 186 SNPs, compared with 596.72–598.94 Mb and 94 SNPs for LD thresholding, and 597.94–598.94 Mb and 70 SNPs for Gabriel. These blocks contributed 20.86%, 18.54%, and 12.15% of the summed block variance within each method, respectively (Tables S8–S10). For YR, the highest-ranked graph block was on chromosome 2D at 579.90–594.19 Mb, whereas the highest-ranked LD-threshold and Gabriel blocks were on chromosomes 7B and 2B, respectively. For each blocking method, we identified OzWheat blocks that ranked among the top 100 by variance for both LR and YR. In 27 genomic regions, blocks from at least two methods met this criterion and overlapped in position (Fig. 4A).

**Fig. 3.**
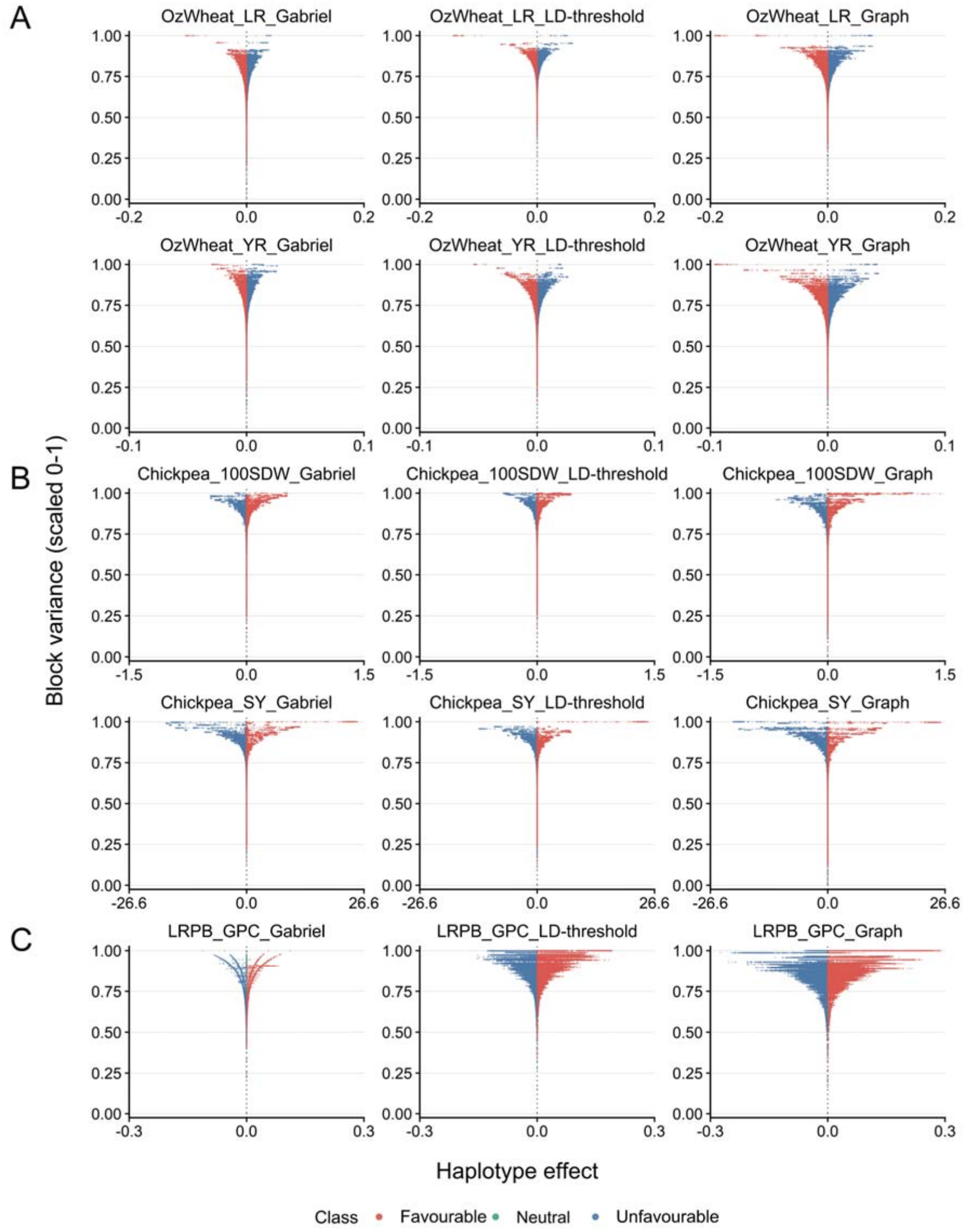
Relationships between scaled block variance and estimated haplotype effects across three crop populations. (A) Leaf rust (LR) and stripe rust (YR) in OzWheat. (B) 100-seed weight (100SDW) and seed yield (SY) in chickpea. (C) Grain protein content (GPC) in the LRPB wheat breeding population. Columns show Gabriel, linear LD-threshold, and graph-connectivity results. Each point represents an observed haplotype within a block, plotted against the variance of the estimated effects of the haplotypes in that block. Block variances were log_10_-transformed and min-max scaled to 0–1 within each method-trait combination. Red, blue, and green indicate favourable, unfavourable, and zero estimated effects, respectively. Negative effects are favourable for LR and YR, whereas positive effects are favourable for 100SDW, SY, and GPC. The dotted vertical line marks zero effect.

**Fig. 4.**
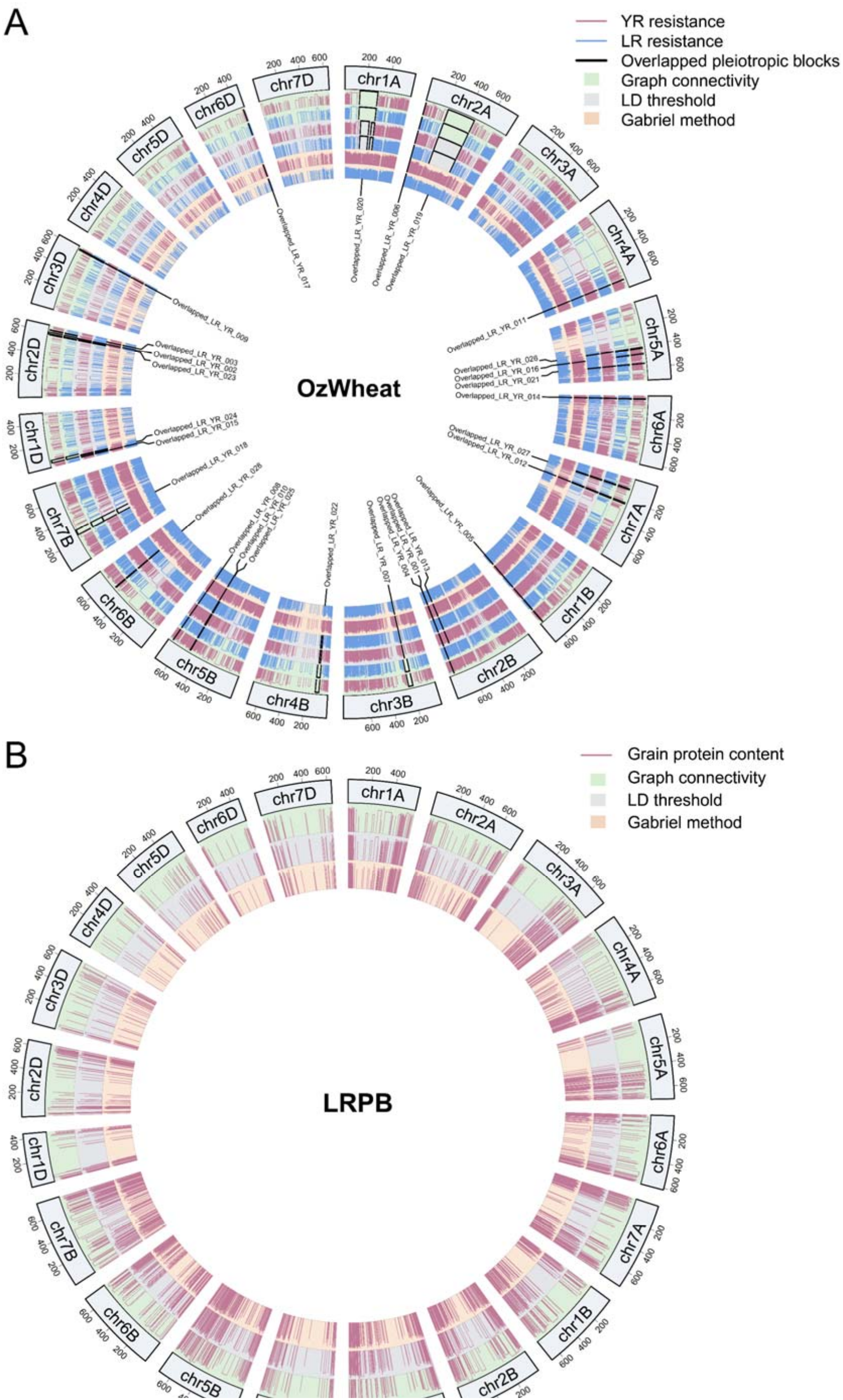
Genome-wide profiles of scaled haploblock variance in OzWheat and LRPB. (A) OzWheat leaf rust (LR) and stripe rust (YR). (B) LRPB grain protein content (GPC). The outer ring shows chromosomes and physical positions in Mb. Method tracks are arranged from outside to inside as the graph method, linear LD thresholding, and Gabriel, with pale green, grey, and pale orange backgrounds, respectively. In (A), paired tracks within each method show YR in red and LR in blue. In (B), red step lines show GPC. Step-line heights indicate the variance of estimated haplotype effects within each block, after log_10_ transformation of positive variances and scaling to 0–1 within each method-trait combination. In (A), black outlines and labels identify physical-overlap regions supported by at least two methods. Within each contributing method, the associated block belongs to the top 100 variance-ranked blocks for both LR and YR.

Grouping the top 100 blocks from each method by physical overlap identified shared and method-specific loci, with overlapping blocks counted as a single locus. In OzWheat, 44 LR loci and 38 YR loci were represented by all three methods, while 25 LR loci and 23 YR loci were represented only by graph-derived top-ranked blocks (Fig. S13). Chickpea had 92 distinct loci for 100SDW and 85 for SY after overlap grouping. Of these, 52 and 53, respectively, were shared by all three methods, and 15 and 12 were represented only among the graph-derived top-ranked blocks (Fig. S14). LRPB GPC had 122 distinct loci, including 68 shared by all three methods and nine represented only by the graph method (Fig. S15). Because agreement or disagreement among methods does not indicate which block definition is biologically more meaningful, we next examined their correspondence with known genes and loci.

In OzWheat, among the 100 highest-variance blocks for each trait and method, 21 graph blocks directly overlapped previously reported LR loci, compared with five Gabriel and seven LD-threshold blocks. For YR, the corresponding counts were 27, eight, and 15, respectively (Tables S18 and S19). Results using a >0.5% block-variance contribution threshold are also provided in Table S18. In chickpea, among the top 100 variance-ranked blocks for each trait and method, 23 graph blocks colocalised with previously reported seed weight loci, compared with 20 Gabriel and 11 LD-threshold blocks (Tables S20 and S21). For SY, the corresponding counts were 10, six, and five, respectively. In LRPB, the highest-variance graph block, 6A_00008, covered *Gpc-A1/NAM-A1*, and another high-variance graph block, 6B_00005, covered *Gpc-B1/NAM-B1* (Fig. 4; Table S22). The corresponding high-ranked LD-threshold interval and Gabriel singleton near *Gpc-A1* ended approximately 2.94 Mb from the gene. *Gpc-B1* provided a direct example of contrasting coverage (Fig. 5). Its graph block spanned 124.81–147.65 Mb, an interval containing 13 SNPs. LD thresholding divided that interval into eight blocks, comprising two multi-SNP blocks and six singletons. *Gpc-B1* lay inside the graph interval but between adjacent LD-threshold blocks.

**Fig. 5.**
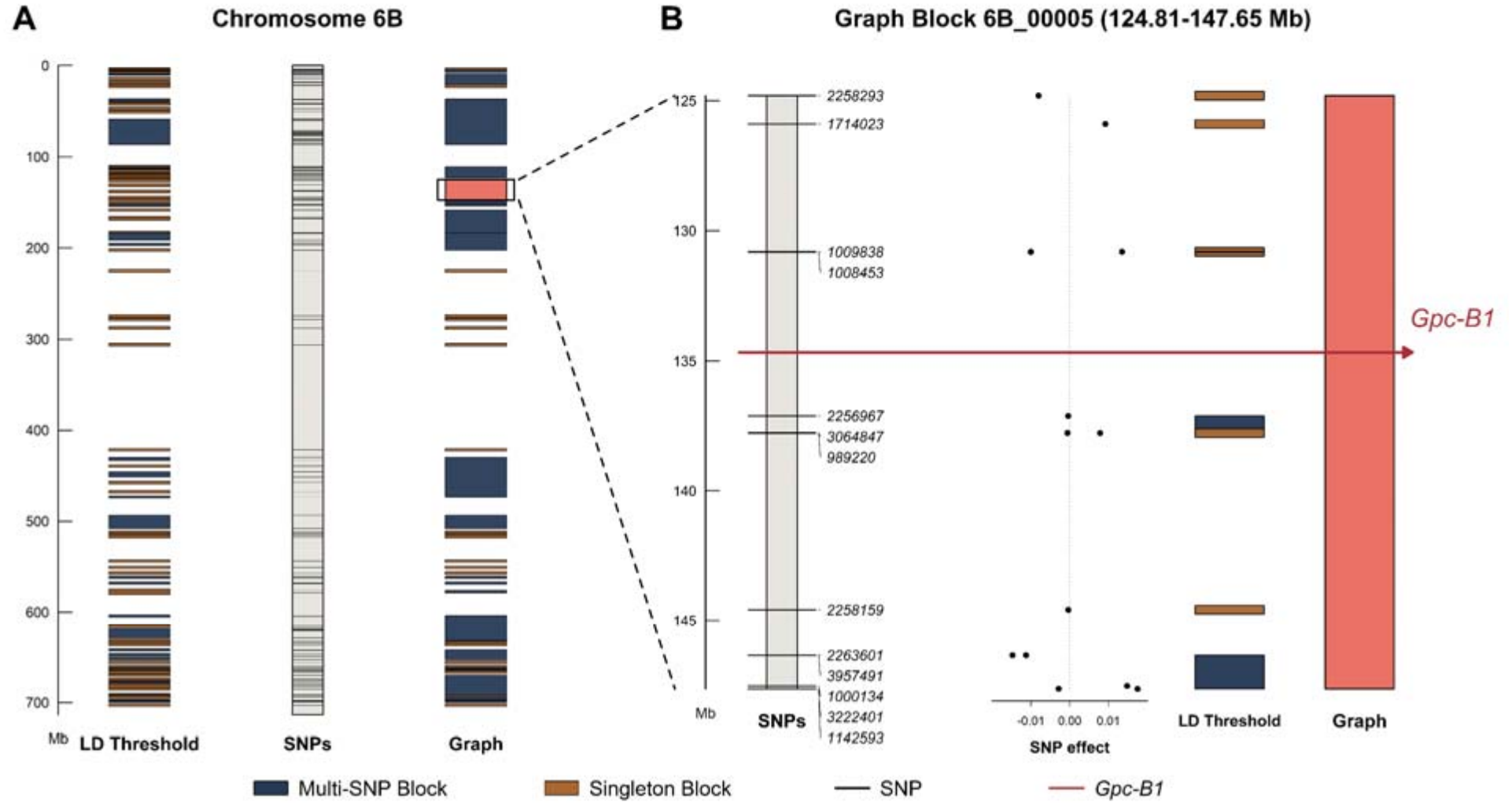
Contrasting block coverage of *Gpc-B1* in the LRPB wheat breeding population. (A) Chromosome 6B, with SNP positions in the central chromosome track, LD-threshold blocks on the left, and graph blocks on the right. Dashed lines connect the highlighted graph block to the enlarged interval in (B). (B) Graph block 6B_00005 spans 124.81–147.65 Mb. Tracks show SNP positions, estimated SNP effects, LD-threshold blocks, and graph blocks from left to right. All 13 markers within the physical span are shown and labelled by their identifiers. Black points show their estimated effects at the corresponding physical positions. The LD-threshold method divides the same interval into eight blocks, comprising six singletons and two multi-SNP blocks. Dark blue denotes multi-SNP blocks, orange denotes singletons, and black ticks mark SNP positions. The graph block containing *Gpc-B1* is highlighted in light red, and the red horizontal arrow marks the gene position. Both methods use *r*² = 0.8 for their respective LD-threshold or core-LD setting.

### 3.3. Graph-derived haplotypes show trait- and model-dependent predictive ability

Increasing the LD threshold increased block counts in both graph and linear analyses, but changes in observed haplotype counts differed among populations (Tables S23–S25). In OzWheat, graph haplotype counts remained within 74,365–76,539 across thresholds of 0.5–0.9, compared with 76,158–79,753 for LD thresholding (Table S23). In chickpea, graph haplotype counts increased from 435,777 at 0.4 to 538,883 at 0.9, and LD-threshold counts increased from 873,418 to 1,257,594 (Table S24). In LRPB, graph counts ranged from 81,756 to 98,734 (Table S25).

Genomic predictive ability depended on the trait, statistical model, blocking method, and LD threshold used (Fig. 6; Tables S26–S27). For OzWheat LR, the highest mean predictive ability was 0.788 with graph haplotypes at an *r*^2^ threshold of 0.8 under BayesB, compared with 0.769 for LD-threshold haplotypes at the same threshold, 0.733 for Gabriel haplotypes, and 0.763 for the SNP baseline under the same model. BayesA gave similar best predictive abilities for graph and LD-threshold haplotypes, at 0.780 and 0.781. Graph haplotypes exceeded LD-threshold haplotypes in 11 of the 15 threshold-matched comparisons across BayesA, BayesB, and BayesC (Fig. 6A). These gains were trait-dependent. For OzWheat YR, SNP-based prediction retained the highest mean predictive ability within each model (Fig. 6B).

**Fig. 6.**
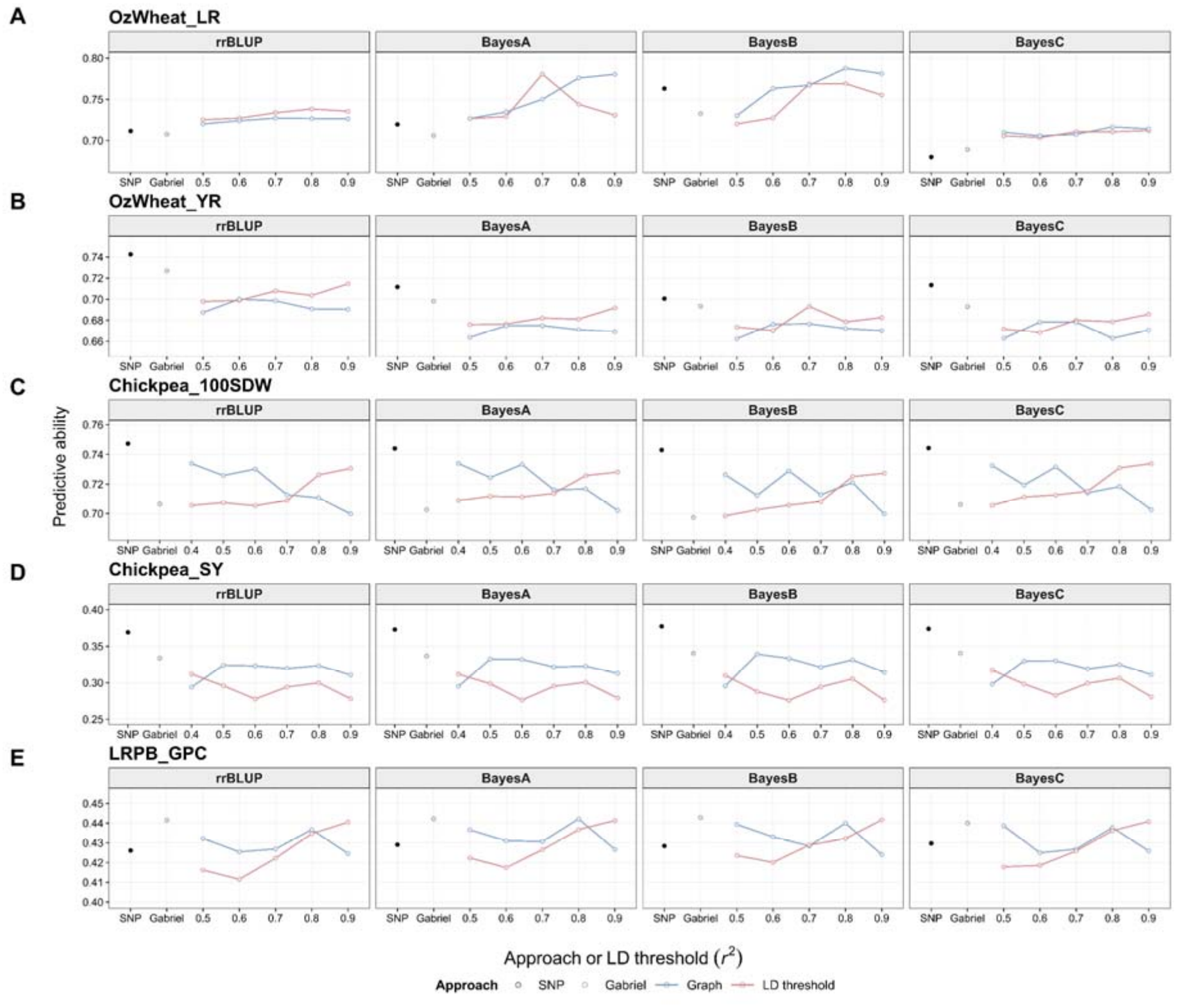
Genomic predictive ability using SNPs and haplotypes in three crop populations. Rows show (A) OzWheat leaf rust (LR), (B) OzWheat stripe rust (YR), (C) chickpea 100-seed weight (100SDW), (D) chickpea seed yield (SY), and (E) LRPB grain protein content (GPC). Columns show rrBLUP, BayesA, BayesB, and BayesC. SNP-based predictions are compared with predictions based on haplotypes defined by Gabriel blocking, the graph method, and linear LD thresholding. LD thresholds ranged from 0.5 to 0.9 in wheat and from 0.4 to 0.9 in chickpea. Black, grey, blue, and red points represent SNP, Gabriel, graph, and linear LD-threshold results, respectively. Predictive ability was measured as the Pearson correlation between predicted values and phenotypic best linear unbiased estimates (BLUEs) within each validation set.

In chickpea, predictive ability was substantially higher for 100SDW than for SY across all four models, and SNP-based prediction gave the highest mean within each trait-model combination (Fig. 6C, D). Graph haplotypes exceeded LD-threshold haplotypes in 11 of the 18 threshold-matched comparisons for 100SDW and 15 of 18 for SY across BayesA, BayesB, and BayesC. For SY, the best graph-based predictive abilities ranged from 0.330 to 0.339, compared with 0.310–0.317 for LD thresholding and 0.337–0.340 for Gabriel.

For LRPB GPC, the highest mean predictive ability among graph-based models was 0.442 at an LD threshold of 0.8 under BayesA, compared with 0.429 for the SNP baseline under the same model (Fig. 6E). Graph haplotypes exceeded LD-threshold haplotypes in 11 of the 15 threshold-matched comparisons across BayesA, BayesB, and BayesC. The best graph threshold was 0.8 under BayesA and BayesB but 0.5 under BayesC, indicating that the preferred block definition differed among prediction models.

### 3.4. Block definition affects the response to targeted haplotype selection, particularly when few blocks are targeted

We simulated 50 cycles of recurrent selection for YR resistance in OzWheat, with founders chosen by OHS and progeny selected on summed local GEBV across the target blocks defined by each method. Response was measured as the mean whole-genome GEBV of all progeny, with lower values indicating greater predicted resistance (Fig. 7). Two patterns were evident. First, cycle-50 GEBVs became less negative as fewer blocks were targeted, ranging from −10.31 to −9.79 in All_blocks and from −2.02 to −1.05 in Top_20. Second, the graph method produced the lowest mean GEBV in all four scenarios, with clearer separation from both reference methods in Top_100 and Top_20.

**Fig. 7.**
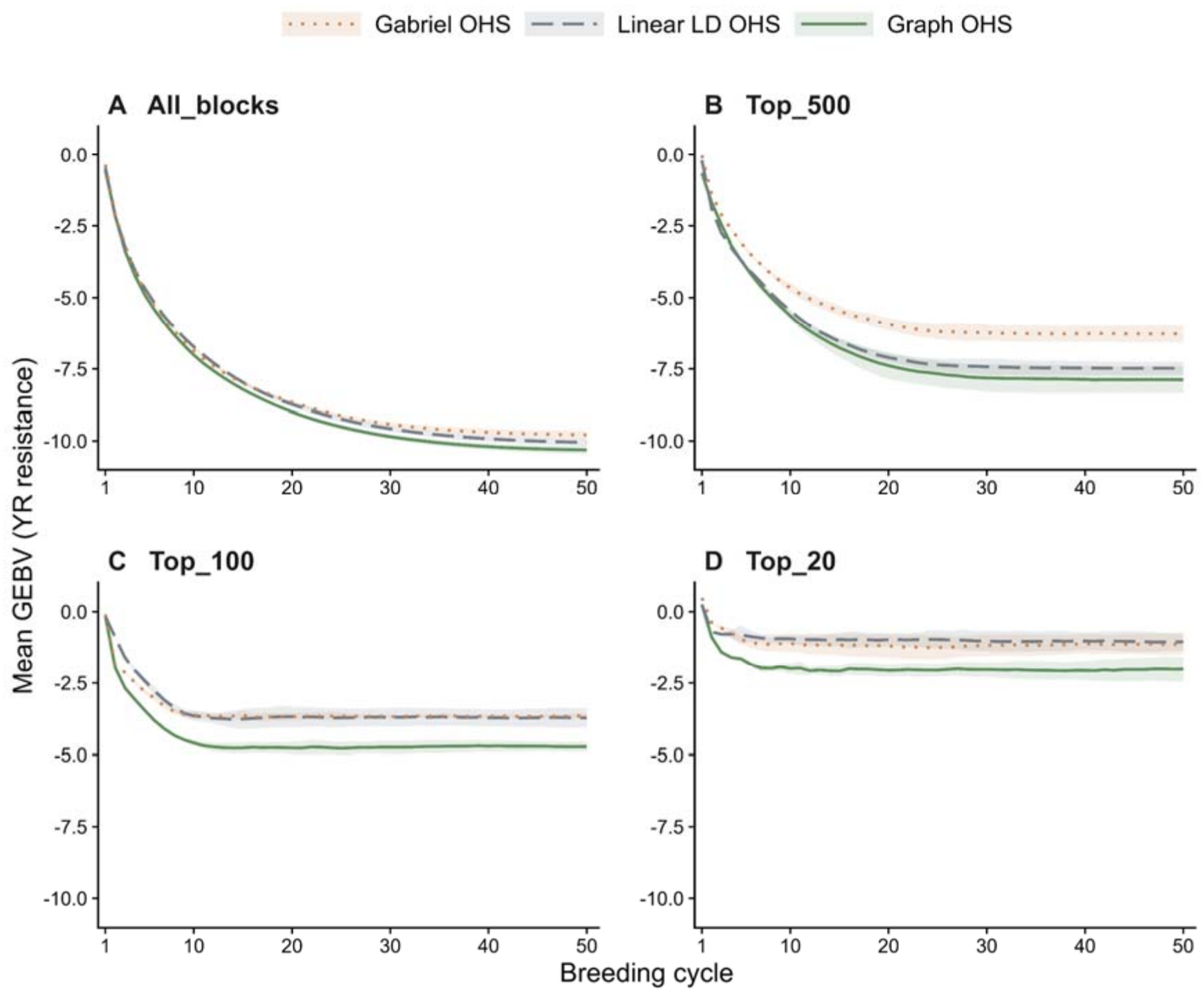
Predicted response to haplotype-based selection for stripe rust (YR) resistance in OzWheat. Selection targeted (A) all blocks (All_blocks) or the (B) 500, (C) 100 or (D) 20 highest-variance blocks defined by each method. Orange dotted, grey dashed and green solid lines represent Gabriel blocking, linear LD thresholding and the graph method, respectively. Each line shows the mean whole-genome GEBV of all progeny before selection across five simulation replicates. Shading denotes ± standard deviation (SD) among replicate means. Progeny were selected on the summed local GEBV across the target blocks. Lower whole-genome GEBV indicates greater predicted YR resistance. GEBV, genomic estimated breeding value.

When all blocks were targeted, the three methods followed similar trajectories, and the graph method reached a slightly lower mean GEBV at cycle 50 (−10.31, compared with −10.05 for linear LD thresholding and −9.79 for Gabriel; Fig. 7A). In the Top_500 scenario, Gabriel gave a weaker response (−6.28), whereas the graph method and linear LD thresholding were closer, with the graph method marginally lower (−7.88 versus −7.48; Fig. 7B). Differences became clearer in Top_100, where the graph method reached −4.73, compared with −3.72 for linear LD thresholding and −3.65 for Gabriel (Fig. 7C). In Top_20, mean progeny GEBV changed little after cycle 10, by which time a single haplotype was fixed among the selected parents at 14–20 of the 20 target blocks across methods and repeats. At cycle 50, mean GEBV was −2.02 under the graph method, compared with −1.05 for linear LD thresholding and −1.14 for Gabriel (Fig. 7D). In the simulations for chickpea SY and LRPB GPC, the graph method also achieved the highest final mean GEBV (higher values are favourable for both traits) when the 100 or 20 highest-variance blocks were targeted (Fig. S16).

## 4. Discussion

Haploblock definition influenced both genetic analyses and breeding decisions in this study. Across three contrasting crop populations, the graph method reduced block fragmentation and retained additional high-variance regions overlapping known loci, while remaining computationally efficient with dense resequencing data. The graph method gave competitive genomic predictive ability, although performance depended on the trait and model. In breeding simulations, graph-defined haploblocks supported higher predicted genetic gain under targeted selection, particularly when few blocks were targeted.

### 4.1. The graph method accommodates contrasting LD structures

The main distinction of the graph method is that core blocks are defined by LD connections among SNPs, including nonconsecutive markers, rather than by consecutive extension along the chromosome. Weak LD between adjacent markers need not interrupt a core block if another qualifying LD path connects them. This distinction may be useful where marker coverage is uneven or where genetic maps are of poor quality, with incorrectly positioned markers in some regions. Including every marker between two endpoints and retaining only LD-supported members can produce different haplotype definitions. Across the three populations, the graph method generated larger blocks and fewer singletons, consistent with these differences in construction (Fig. 2; Fig. S7).

BigLD provides an earlier example of using graphs for LD-based blocking in human datasets [19]. It groups highly correlated, potentially nonconsecutive SNPs into LD bins and uses interval graphs to organise their overlapping physical spans. HaploVar applies density-based spatial clustering of applications with noise (DBSCAN) to pairwise LD data to define local haplotypes, using neighbourhood and minimum-density parameters to control SNP grouping [53]. In contrast, the graph method uses connected components of a window-restricted LD graph for core grouping, followed by physical projection, overlap selection, and block refinement (Fig. 1). A connected component does not require every SNP pair to exceed the LD threshold, making the core rule less restrictive than the clique-based grouping used to construct BigLD bins, and restricting LD calculations to local windows avoids constructing a full pairwise LD matrix. Methods such as Gabriel and HaploBlocker apply still different rules to the same marker data [8,10,14]. For LD-based methods, block membership depends on the rules for grouping SNPs as well as on the LD threshold. Blocks covering the same locus can therefore differ in size and in the markers that contribute to their local GEBV.

The contrast between methods was particularly clear in the LRPB population, where Gabriel returned mostly singletons (2,893 of 2,965 blocks) and the graph method retained 359 multi-SNP blocks (Table S6). This result is relevant to breeding datasets with relatively low marker coverage, such as the 3,051 mapped SNPs available here. The chickpea analysis extends the application to dense resequencing data with much quicker LD decay. Together, these cases show that the framework can accommodate substantially different marker densities and LD patterns in crops.

The graph method generates larger blocks, but such blocks should not be treated as intrinsically better blocks. Very small blocks offer little distinction from individual SNPs, whereas very large blocks may combine separate genetic signals [8,19]. Fixed windows can also split a functional region or group independent loci simply because they fall within the same window. The gap constraints and refinement rules limit long connections through indirect LD paths, but neither graph connectivity nor physical continuity establishes that a segment is inherited without recombination. Wang et al. [11] showed that block-like LD patterns can arise without recombination hotspots and depend on population history as well as recombination. Hence, block boundaries do not necessarily correspond to functional boundaries. The value of the larger graph blocks in this study lies in their downstream performance, including the additional high-variance regions overlapping with known loci, rather than their size alone.

The framework allows LD thresholds to be set separately for core block formation, extension, bridging and refill, as well as for individual subgenomes or chromosomes. In the main analysis, lower thresholds for these later steps allowed weaker local LD links to extend or connect core blocks. To test whether this explained the larger graph blocks, we repeated the analysis with all thresholds set to the core threshold. The graph method still produced fewer total blocks and larger mean block spans than linear LD thresholding in OzWheat and chickpea, indicating that these patterns were not solely attributable to the lower thresholds used in these steps (Table S7). This flexibility allows the framework to accommodate contrasting LD structures without requiring a single threshold configuration across crop populations.

The chickpea benchmark shows that the graph workflow can process dense resequencing data on a local computer in less time than either reference method (Table S5). This efficiency likely reflects storing only qualifying LD edges, calculating LD in C++ through Rcpp [28], and reusing the edge table during refill, although the benchmark compared complete implementations and did not isolate these contributions. Peak memory comparisons should be interpreted cautiously, because PLINK 1.9 reserves a large share of system memory by default regardless of dataset size. Benchmarks with increasing sample and marker numbers would be needed to characterise computational scaling.

### 4.2. Block definitions affect local GEBV and candidate region interpretation

Local GEBV analysis summarises estimated marker effects within chromosomal segments, allowing linked effects to be examined together [5,30]. Shaffer et al. [5] demonstrated this approach at barley row-type loci and showed that blocking parameters changed the extent of the identified regions. This study extends this comparison to different blocking rules. Haplotype effects were obtained from genome-wide SNP effect estimates, so block membership determines which SNP effects are summed. Therefore, the wider effect ranges and altered block-variance rankings under the graph method reflect both a different grouping of local genetic signals and the larger number of SNP effects summed within each block.

The graph method identified additional high-variance blocks colocalised with previously reported wheat rust loci and chickpea seed weight and yield loci, while some high-variance blocks overlapped known wheat GPC genes (Tables S18–S22). Because larger intervals are more likely to overlap known loci by chance, these counts do not by themselves show that graph blocks are more biologically accurate, but they do show that known loci were retained among the highest-ranked graph regions. The *Gpc-B1* gene fell within a high-variance graph interval but between adjacent LD-threshold blocks (Fig. 5). The nearest genotyped SNP, located 2.46 Mb away, had a small estimated effect under the shrinkage-based rrBLUP model [43], but this does not imply that *Gpc-B1* has a small effect on GPC. By connecting markers through local LD relationships, the graph method retained the surrounding region for joint interpretation, whereas linear blocking divided it into smaller units. Consistent with the ability of haplotype-based analysis to detect associations missed by single SNPs [54], this example suggests that reducing block fragmentation can help retain regional signals that are less apparent from individual SNP effects. Jiang et al. [2] showed that haplotype prediction models can represent local marker interactions under particular encoding and model assumptions; the mapping effects estimated here, however, were sums of additive SNP effects and did not directly estimate these interactions [5].

Breeders can compare local GEBV across lines to identify parents carrying favourable haplotypes at different target blocks, including favourable disease resistance haplotypes in accessions with relatively poor overall resistance [30]. These results indicate that block definition affects both the estimated local genetic effects and the segments available for stacking and that the methods we compared suit different purposes. Linear LD thresholding may be useful when smaller, contiguous blocks are preferred for comparing donor segments, for example during introgression. The graph method may help interpret broader regions that would otherwise be fragmented, as illustrated around *Gpc-B1*, and is better suited to sparse or unevenly spaced breeding chips, where Gabriel returned mostly singletons. Gabriel, which relies on confidence intervals for *D*′, performed more comparably to the other methods with denser marker data. Therefore, these methods can be viewed as complementary options, with the choice depending on marker density, LD structure, and the purpose of the analysis.

### 4.3. Genomic prediction depends on trait, model, and haplotype representation

Haplotypes were constructed from all SNPs assigned to each block, and block construction did not use trait information. Combining SNPs into blocks does not necessarily reduce the number of predictors, because a multi-SNP block can contain many distinct haplotypes, including rare types whose effects are difficult to estimate in a limited population [8]. Table S17 helps interpret this balance: graph blocks in LRPB had higher Shannon entropy and lower major-haplotype frequencies, indicating less dominance by a single haplotype, but also more rare types. Entropy and expected heterozygosity summarise haplotype distributions and can help guide the choice of blocking method and frequency filters. However, greater diversity does not necessarily improve predictive ability, which also depends on how haplotypes are filtered and encoded. For example, Hess et al. [55] found that retaining only frequent haplotypes reduced computation with little loss of prediction accuracy for short blocks in dairy cattle. Both block definition and predictor selection should be considered when comparing prediction models.

Graph-derived haplotypes improved mean predictive ability over the SNP baseline for OzWheat LR and LRPB GPC in selected Bayesian models, although the differences were small (0.025 and 0.013, respectively), and generally exceeded linear LD-threshold haplotypes in the corresponding comparisons (Fig. 6). SNP prediction remained best for OzWheat YR and the chickpea traits. One possible explanation is that graph blocks capture large-effect loci more completely: the highest-variance graph block for LR, on chromosome 3D, alone accounted for 20.86% of summed block variance (Table S10). For LRPB GPC, where only 3,051 SNPs were available, haplotypes may also recover local LD information that sparse individual markers capture incompletely, whereas in the densely resequenced chickpea panel, individual SNPs may already tag local variation well. This trait and dataset dependence agrees with Weber et al. [8], who found that no blocking method was best across all crop datasets and traits, and with Difabachew et al. [56], who obtained different rankings of LD-based, fixed-window, and HaploBlocker methods across 11 winter wheat traits. The best LD threshold also differed among prediction models, consistent with BayesA, BayesB, and BayesC using different assumptions about effect variances and shrinkage that suit traits with different genetic architectures [51]. Overall, block definitions and LD thresholds should be evaluated alongside SNP-based prediction for the target trait, prediction model, and training-validation scheme [8,56].

### 4.4. Block definition matters most when selection targets a few haplotypes

OHS has been used to select complementary parents for disease resistance in wheat [18,30,32], and in barley, lines carrying more favourable haplotypes showed stronger adult-plant resistance to LR [35]. In a previous wheat YR simulation, founders were chosen by OHS and subsequent generations were selected on whole-genome breeding values [32]. Here, progeny were selected only on the target regions used to choose their parents. This resembles a breeding programme in which MAS is used to combine favourable alleles or haplotypes at a small number of specified loci [22,57], as demonstrated for bacterial blight resistance in rice [58], and allows the effect of block definition on both parent and progeny selection to be examined. In OzWheat, the advantage of the graph method was more pronounced in Top_100 and Top_20 than in All_blocks and persisted into later cycles (Fig. 7). Similar results for final predicted performance in chickpea and LRPB under Top_100 and Top_20 extend this observation to seed yield and grain protein content (Fig. S16). Because progeny were selected on the summed local GEBV of the target blocks, the selection score depended on which SNPs those blocks contained, not on how the SNPs were partitioned among them. When all blocks were targeted, the selection score therefore approached whole-genome GEBV under every method, and the remaining differences may reflect the different founder sets chosen by OHS, stochastic recombination and selection, and, for the graph method, the internal SNPs excluded during refill. With fewer targets, block boundaries and variance rankings determine which markers contribute to progeny selection. In OzWheat, the 20 highest-variance graph blocks covered 3,291 SNPs, compared with 2,098 for linear LD thresholding and 1,059 for Gabriel (Tables S8–S10), so more SNPs contributed to selection for the same number of targets. Comparisons based on equal numbers of target blocks differ in both marker coverage and the founders chosen by OHS. The graph method may therefore be particularly useful when breeders aim to combine favourable haplotypes at a limited number of genomic regions, provided the larger regions it defines can be tracked in practice.

Under Top_20 in OzWheat, a single haplotype was fixed among the selected parents at 14–20 target blocks by cycle 10, after which mean progeny GEBV changed little under all methods. Once target regions are fixed, further gain depends on variation elsewhere in the genome, so targeted haplotype stacking could be used to pyramid a defined set of high-value regions, followed by genomic selection on the wider genome. Once their effects have been confirmed in the breeding population, markers for those haplotypes could guide both the choice of complementary donors and the selection of progeny carrying the desired combinations. These predictions are based on rrBLUP effects that were used both to select progeny and to evaluate response, and the simulation did not include selfing or doubled-haploid steps, so they require validation in breeding populations.

### 4.5. Limitations and future directions

Although we evaluated the framework across contrasting populations, block membership and local genetic effects may still vary across populations, breeding generations, and environments. LD patterns depend on population history [11], so blocks defined in one breeding population may not retain the same membership elsewhere or after further recombination and selection during breeding. Experimental evolution in *Drosophila simulans* has likewise shown that founder haplotype structure shapes the response to selection [59], underlining the distinction between statistical blocks and haplotype combinations transmitted across generations. Environmental responses also deserve attention. In barley, local GEBV mapping using latent environmental covariates identified haplotypes associated with water-stress response [60], and favourable haplotypes for yield also differed among environmental clusters [61]. Extending these analyses to different block definitions could help assess how blocking methods affect the identification of haplotypes with broadly favourable or environment-specific effects.

Graph parameters, including the core LD threshold, search window, and permitted gaps, were set separately for each population based on its LD structure and marker density. Although the sensitivity analysis indicated that the main patterns in OzWheat and chickpea were robust to the auxiliary thresholds (Table S7), general guidance for choosing these parameters in new populations is not yet available, and systematic evaluation across more crops and genotyping platforms would help establish sensible defaults. We also compared the graph method with two established reference methods only; direct comparison with other tools such as BigLD, HaploBlocker, and HaploVar under a common downstream framework would further clarify their relative strengths.

Haplotype phase and ploidy also affect how blocks can be interpreted. In the unphased chickpea and LRPB catalogues, haplotypes represented observed multi-locus genotype patterns, which in heterozygous individuals do not identify which alleles occur together on the same chromosome. Using such patterns as inherited units in crossing designs therefore requires consideration of phase and recombination [9]. Polyploid crops add further challenges: homoeologous sequences complicate marker assignment in allopolyploids such as wheat and rapeseed, while allele dosage and multiple homologues complicate phasing in autotetraploid potato, and haplotype reconstruction becomes increasingly difficult with higher ploidy [62].

The analyses also represent genetic variation using SNPs positioned on a single linear reference genome. This limitation applies to SNPs obtained by resequencing as well as by SNP chip-based genotyping. Structural variants and sequences absent from the reference may be incompletely represented, even when nearby SNPs tag some of their effects. Comparative wheat assemblies have revealed extensive rearrangements, introgressions, and differences in gene content associated with breeding history [63]. Such differences may complicate haploblock definition in diverse panels, where a single reference may not represent local marker order and sequence content across accessions. In chickpea, genotyping sequences present in the pangenome but absent from the CDC Frontier reference [6] could distinguish haplotypes that share the same SNP pattern. Incorporating such information, together with more reliable phasing and recombination maps, could improve the biological interpretation of blocks [9].

The usefulness of a haploblock may vary among traits, as suggested by the genomic prediction comparisons, and functional information and validation of local GEBV effects could further help identify suitable breeding targets [3]. Likewise, the simulated responses to selection (Section 4.4) require validation in practical breeding programmes, where haplotype catalogues from different blocking methods could guide the evaluation of parental combinations and haplotype introgression. The graph method is now available in <u>HapSelect v2.0.0</u> [41] as <u>graph_strategy()</u>, allowing alternative block definitions to be assessed within the same analysis and breeding workflow.

## 5. Conclusions

How markers are grouped into haploblocks is not a neutral preprocessing choice. We developed an LD-based graph-connectivity method for haplotype blocking and evaluated it across three contrasting crop populations. By connecting informative LD relationships, including those between nonconsecutive markers, the graph method produced less fragmented blocks and remained computationally efficient across contrasting marker densities and LD patterns. The choice of blocking method changed local GEBV, haplotype-based mapping, and genomic prediction: graph-derived blocks recovered additional high-variance regions overlapping known loci and modestly improved prediction in certain trait-model combinations, though no single method was best across all traits and models. In recurrent selection simulations, block definition also affected the predicted response, and selection on graph-defined haplotypes gave the strongest response when few blocks were targeted. Block definitions should therefore be evaluated for the target trait, model and breeding population, and the methods compared here can be treated as complementary options. Researchers can now use the graph method in HapSelect v2.0.0 to compare block definitions when identifying favourable haplotypes and selecting complementary parents in other crop populations.

## CRediT authorship contribution statement

**Jingyang Tong:** Writing – original draft, Methodology, Formal analysis. **Meredith McNeil:** Supervision, Resources, Project administration. **Asif Ahmed:** Formal analysis, Resources. **Eric Dinglasan:** Writing – review & editing, Resources, Supervision, Project administration. **Jinguang Tong:** Formal analysis, Resources. **Rutwik Barmukh:** Formal analysis, Resources. **Toyin Abdulsalam:** Resources. **Scott Sydenham:** Resources. **Bertus Jacobs:** Resources. **Will Shaffer:** Validation, Investigation. **Zane Carter:** Validation, Investigation. **Dan Liu:** Validation, Investigation. **Rajeev Varshney:** Resources, Supervision. **Shannon Dillon:** Resources, Supervision, Project administration. **Lee Hickey:** Writing – review & editing, Supervision, Conceptualization, Project administration. **Victor Papin:** Writing – review & editing, Formal analysis, Methodology, Conceptualization. All authors read and approved the final version of the manuscript.

## Declaration of competing interest

The authors declare that they have no known competing financial interests or personal relationships that could have appeared to influence the work reported in this paper.

## Acknowledgements

The funding of this research was provided by the Grains Research and Development Corporation, CSP2510-006RTX. E.D. was supported by the Queensland Government’s Industry Research Fellowships program (AQIRF096-2023RD6). J.T., W.S., and V.P. were supported as Adjunct Postdocs, and D.L. as an Adjunct Ph.D. student, through the Australian Research Council Training Centre in Predictive Breeding for Agricultural Futures (IC230100016). R.V. acknowledges financial support from the Grains Research & Development Corporation for research projects on genomics and pre-breeding in pulses (UMU2403-009RTX; UOQ2403-012RTX; UMU2303-003RTX and UOQ2402-010RTX).

## Supplementary Information

**Fig. S1**. Linkage disequilibrium decay in the OzWheat population.

**Fig. S2.** Chromosome-specific and genome-wide linkage disequilibrium decay in chickpea.

**Fig. S3**. Linkage disequilibrium decay in the LRPB wheat breeding population.

**Fig. S4**. Chromosome-level comparison of haploblock metrics among three blocking methods in OzWheat.

**Fig. S5.** Effects of uniform and subgenome-specific core LD thresholds on graph-block SNP counts in OzWheat.

**Fig. S6**. Chromosome-level and genome-wide comparison of haploblock metrics in chickpea.

**Fig. S7**. Genome-wide haploblock distributions in the LRPB wheat breeding population.

**Fig. S8**. Chromosome-level comparison of haploblock metrics in the LRPB wheat breeding population.

**Fig. S9.** Distributions of rust disease scores and multi-environment BLUEs in OzWheat.

**Fig. S10**. Distributions of multi-environment BLUEs for 100-seed weight and seed yield in chickpea.

**Fig. S11**. Annual grain protein measurements and multi-environment BLUEs in the LRPB wheat breeding population.

**Fig. S12**. Genome-wide profiles of scaled haploblock variance for 100-seed weight and seed yield in chickpea.

**Fig. S13**. Physical-overlap loci among the top 100 variance-ranked blocks from each method in OzWheat.

**Fig. S14.** Physical-overlap loci among the top 100 variance-ranked blocks from each method in chickpea.

**Fig. S15.** Physical-overlap loci among the top 100 variance-ranked blocks for grain protein content in LRPB.

**Fig. S16.** Predicted response to haplotype-based selection for seed yield in chickpea and grain protein content in LRPB.

**Table S1.** Crop populations, genotypic datasets, and phenotypic traits evaluated in this study.

**Table S2.** Key parameters of the graph-connectivity method.

**Table S3**. Parameters used for the LD-based graph-connectivity method in the three crop populations.

**Table S4**. Summary of haploblock metrics for the Gabriel, linear LD-threshold, and graph-connectivity methods in OzWheat and their computational performance.

**Table S5.** Summary of haploblock metrics for the Gabriel, linear LD-threshold, and graph-connectivity methods in chickpea and their computational performance.

**Table S6.** Summary of haploblock metrics for the Gabriel, linear LD-threshold, and graph-connectivity methods in LRPB and their computational performance.

**Table S7.** Haploblock structure under main and uniform graph LD thresholds compared with linear LD thresholding in OzWheat and chickpea.

**Table S8**. Haplotype catalogue and block-level variance summaries for leaf rust and stripe rust in OzWheat using Gabriel blocks.

**Table S9.** Haplotype catalogue and block-level variance summaries for leaf rust and stripe rust in OzWheat using linear LD-threshold blocks.

**Table S10**. Haplotype catalogue and block-level variance summaries for leaf rust and stripe rust in OzWheat using graph-connectivity blocks.

**Table S11**. Haplotype catalogue and block-level variance summaries for 100-seed weight and seed yield in chickpea using Gabriel blocks.

**Table S12.** Haplotype catalogue and block-level variance summaries for 100-seed weight and seed yield in chickpea using linear LD-threshold blocks.

**Table S13.** Haplotype catalogue and block-level variance summaries for 100-seed weight and seed yield in chickpea using graph-connectivity blocks.

**Table S14.** Haplotype catalogue and block-level variance summaries for grain protein content in LRPB using Gabriel blocks.

**Table S15**. Haplotype catalogue and block-level variance summaries for grain protein content in LRPB using linear LD-threshold blocks.

**Table S16.** Haplotype catalogue and block-level variance summaries for grain protein content in LRPB using graph-connectivity blocks.

**Table S17**. Haplotype diversity across blocking methods and populations.

**Table S18**. Colocalisation of high-variance and chi-square-selected blocks with previously reported wheat rust loci in OzWheat.

**Table S19**. Comparison of high-variance leaf-rust and stripe-rust haploblocks with previously reported wheat rust loci in OzWheat.

**Table S20**. Colocalisation of high-variance haploblocks with previously reported seed weight and yield loci in chickpea.

**Table S21.** Comparison of high-variance haploblocks for seed weight and yield in chickpea with previously reported loci.

**Table S22.** Comparison of high-variance haploblocks with previously characterised grain protein content genes in the LRPB wheat breeding population.

**Table S23**. Numbers of haplotypes generated by different blocking methods and LD thresholds for genomic prediction in OzWheat.

**Table S24**. Numbers of haplotypes generated by different blocking methods and LD thresholds for genomic prediction in chickpea.

**Table S25.** Numbers of haplotypes generated by different blocking methods and LD thresholds for genomic prediction in the LRPB wheat breeding population.

**Table S26**. Genomic predictive ability in the OzWheat and LRPB wheat populations.

**Table S27**. Genomic predictive ability in the chickpea population.

## Notes

### Competing Interest Statement

The authors have declared no competing interest.

