## Supplementary material for "A graph-connectivity framework for haplotype blocking in crop populations": Fig. S1 to Fig. S16

[*]Correspondence: Lee Hickey (l.hickey@uq.edu.au); Victor Papin (v.papin@uq.edu.au)


**Running title:** Graph-based haplotype blocking in crops

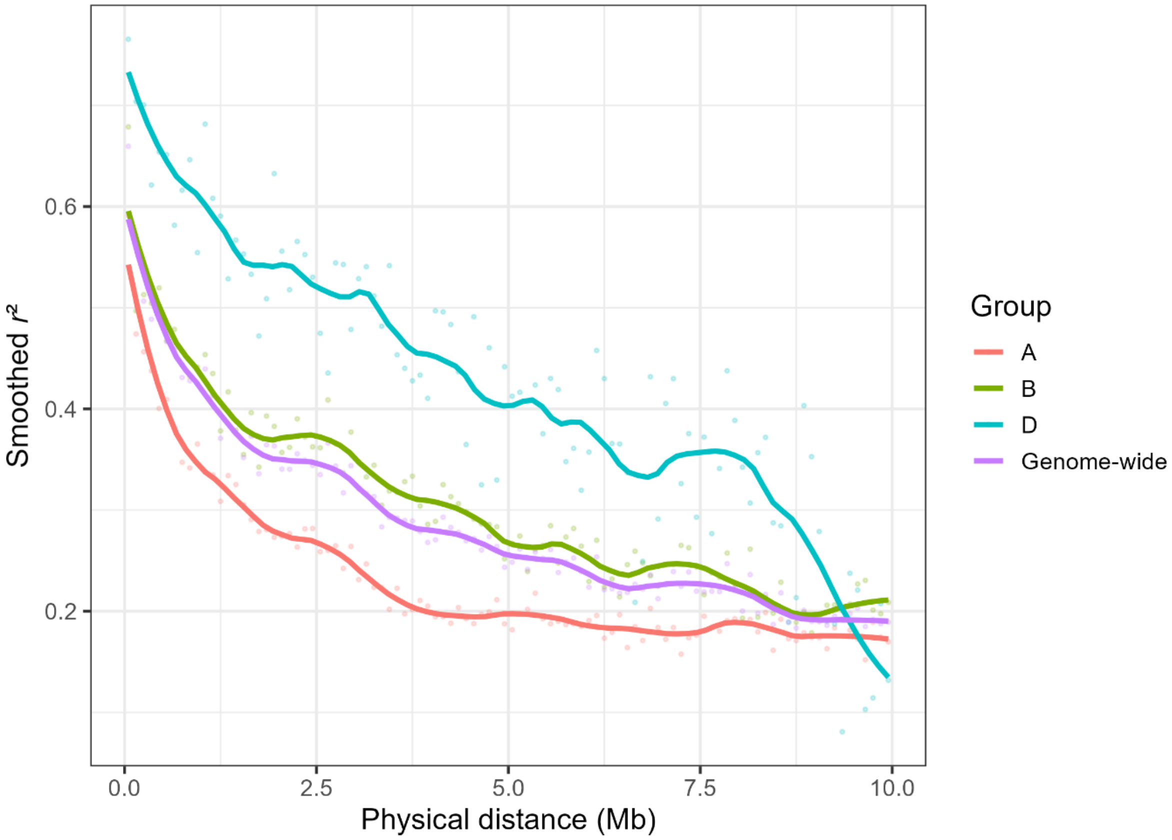



**Fig. S1.** Linkage disequilibrium decay in the OzWheat population. Mean pairwise $r^2$ is plotted against physical distance between markers for the A, B, and D subgenomes and the whole genome. Points represent distance-bin summaries and solid curves show smoothed trends over the 0–10 Mb range. Red, green, cyan, and purple denote the A, B, and D subgenomes and the genome-wide profile, respectively. LD, linkage disequilibrium; Mb, megabases.

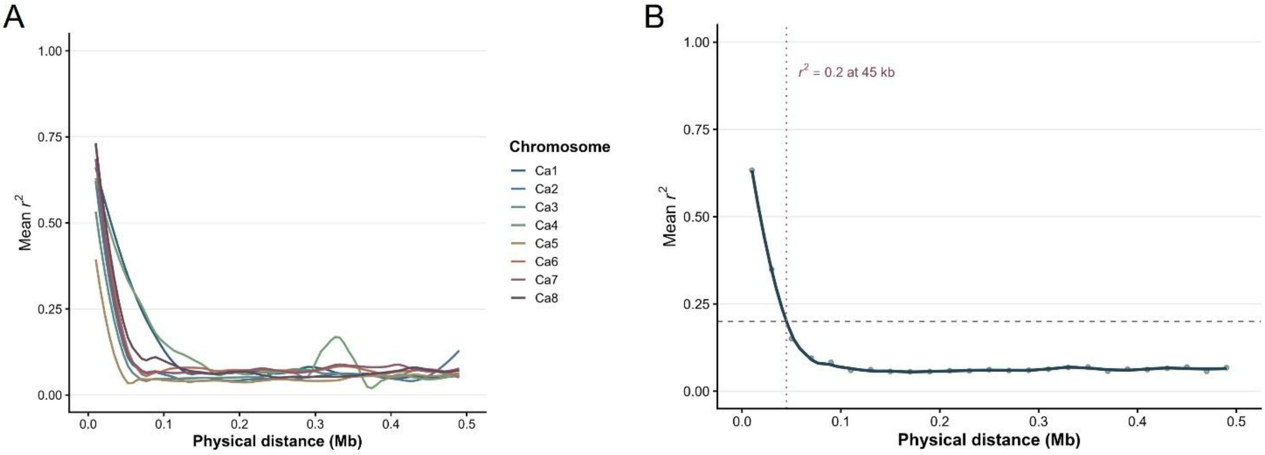


**Fig. S2.** Chromosome-specific and genome-wide linkage disequilibrium decay in chickpea. (A) Mean pairwise $r^2$ as a function of physical distance for chromosomes Ca1–Ca8. (B) Genome-wide mean $r^2$ across distance bins. The horizontal dashed line marks $r^2 = 0.2$, and the vertical dotted line indicates the estimated distance at which the genome-wide curve reaches this value, approximately 45 kb. Curves are displayed over 0–0.5 Mb. kb, kilobases; Mb, megabases.

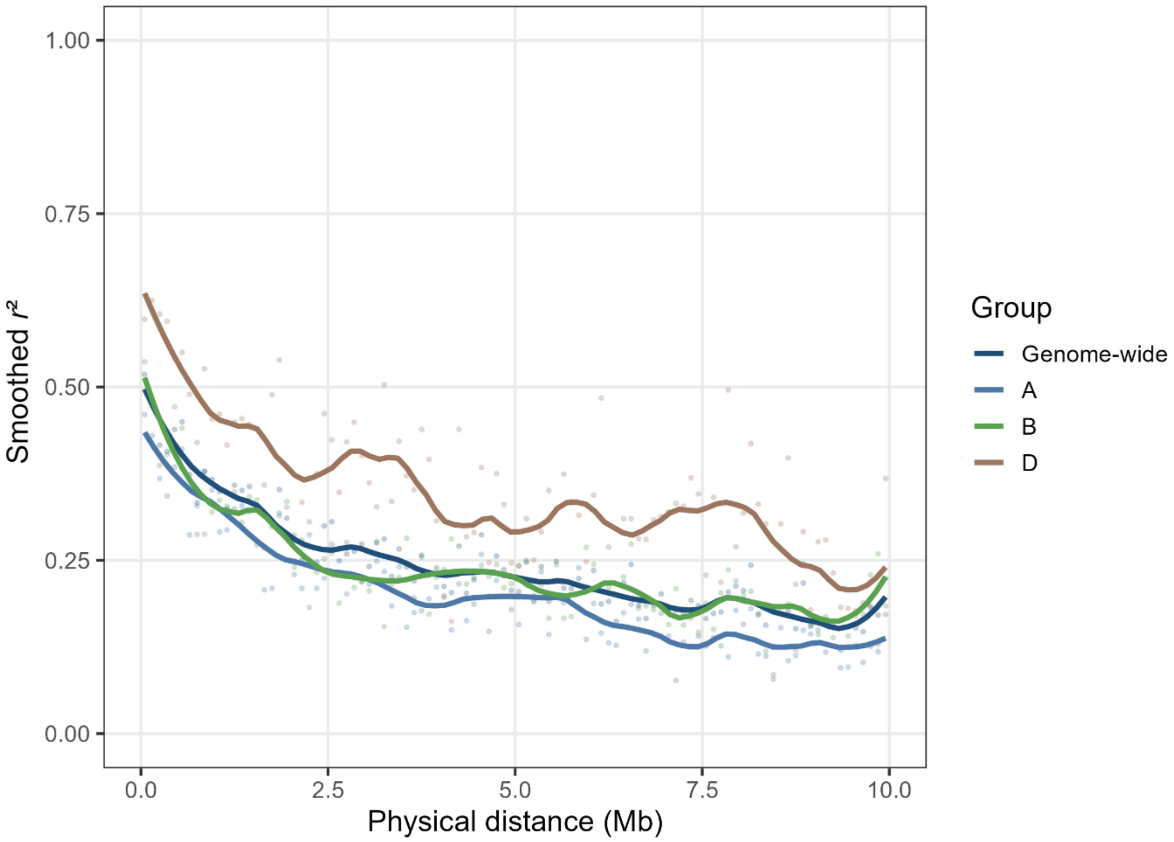


**Fig. S3.** Linkage disequilibrium decay in the LRPB wheat breeding population. Mean pairwise $r^2$ is plotted against physical distance for the A, B, and D subgenomes and the whole genome. Points represent mean $r^2$ in 100-kb distance bins, and solid curves are LOESS-smoothed trends over 0–10 Mb. Dark blue denotes the genome-wide profile; light blue, green, and brown denote the A, B, and D subgenomes, respectively. LD, linkage disequilibrium; LOESS, locally estimated scatterplot smoothing.

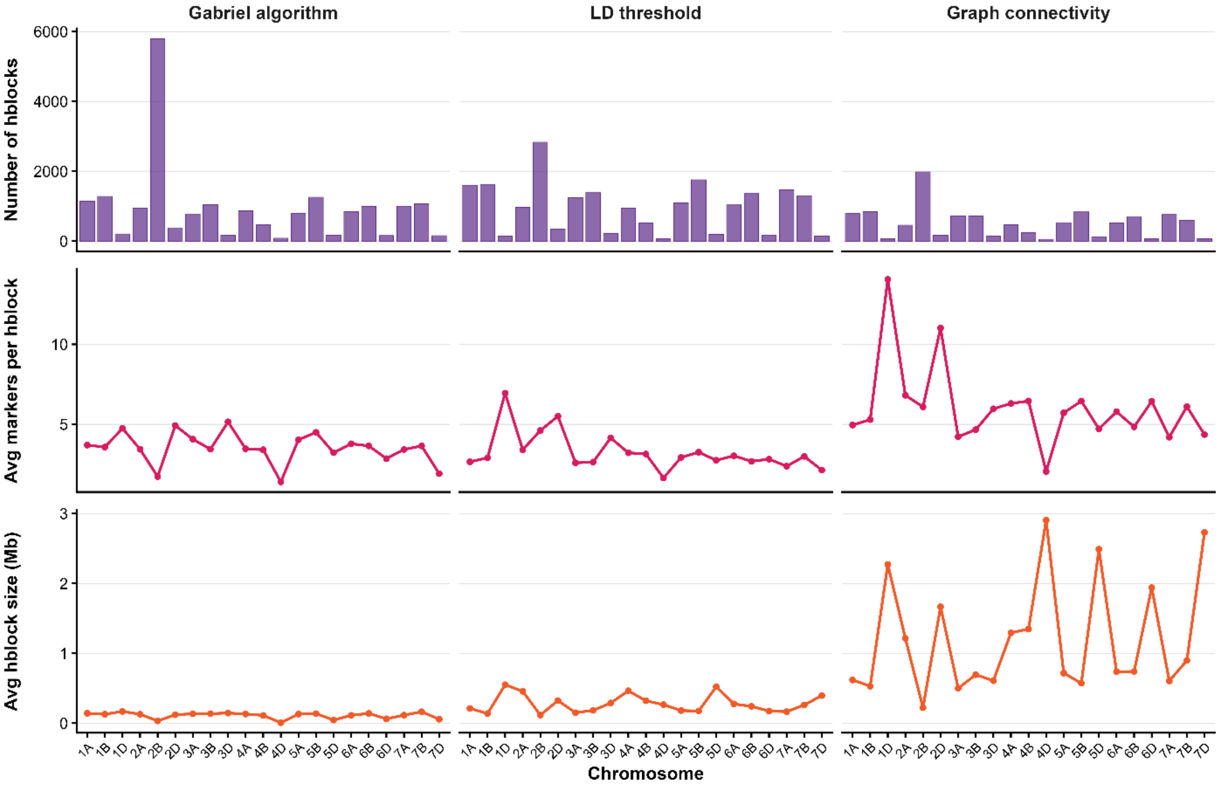


**Fig. S4.** Chromosome-level comparison of haploblock metrics among three blocking methods in OzWheat. Columns show the Gabriel, linear LD-threshold, and graph-connectivity methods. Rows show the number of output blocks, mean number of markers per block, and mean physical block span in Mb across the 21 wheat chromosomes. Bars denote block counts, and connected points summarise the two mean metrics.

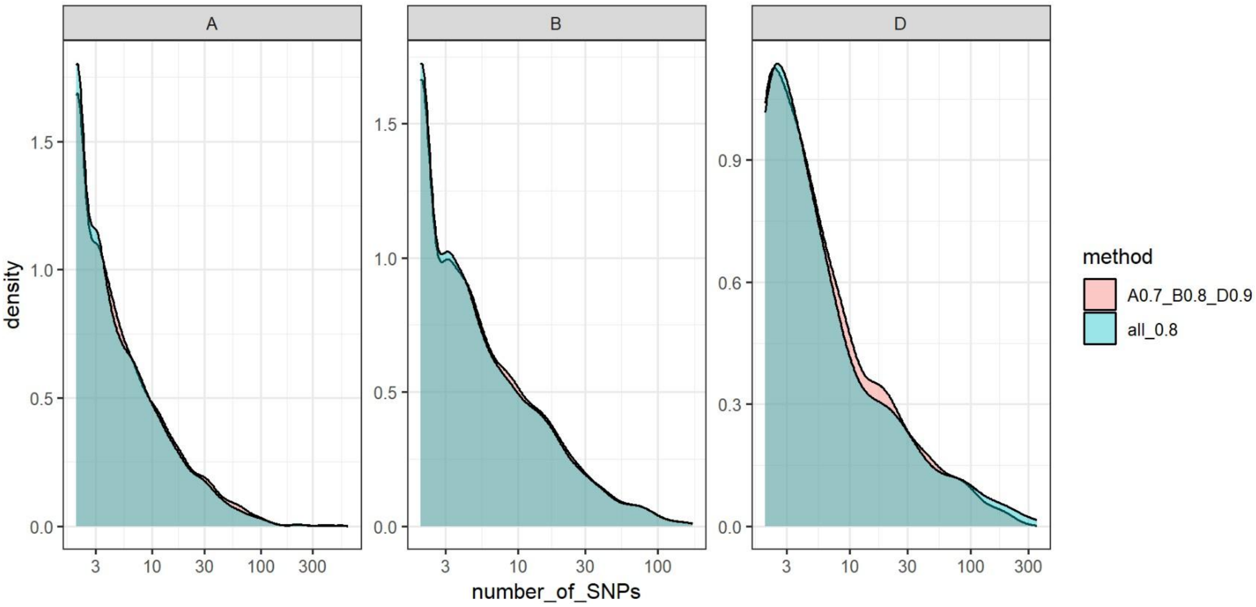



**Fig. S5.** Effects of uniform and subgenome-specific core LD thresholds on graph-block SNP counts in OzWheat. Density curves compare graph blocks generated with a uniform core threshold of $r^2 = 0.8$ across the genome (cyan) and subgenome-specific thresholds of 0.7, 0.8, and 0.9 for A, B, and D, respectively (pink). Panels correspond to the three subgenomes. The horizontal axis shows the number of SNPs per block on a logarithmic scale.

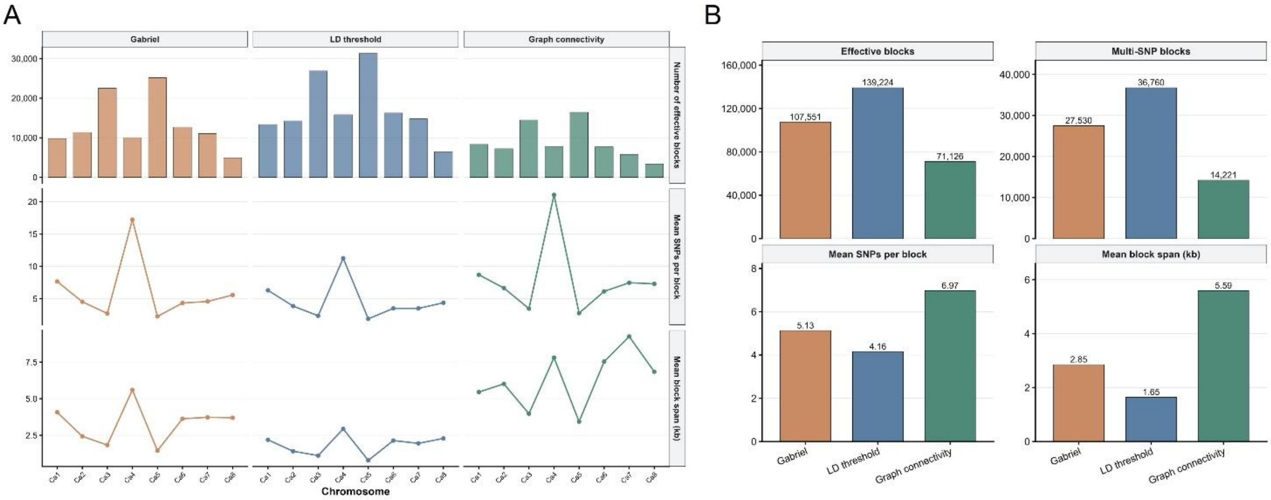


**Fig. S6.** Chromosome-level and genome-wide comparison of haploblock metrics in chickpea. (A) Output block counts, mean SNP counts per block, and mean physical spans across chromosomes Ca1–Ca8. Columns show Gabriel, linear LD-threshold, and graph-connectivity results. (B) Genome-wide totals of effective output blocks and multi-SNP blocks, together with mean SNP counts per block and mean physical spans in kb. Effective output blocks include multi-SNP blocks and retained singletons. Bar labels give the corresponding values. Orange, blue, and green denote Gabriel, LD thresholding, and graph connectivity, respectively. The LD-threshold and graph core thresholds are $r^2 = 0.4$.

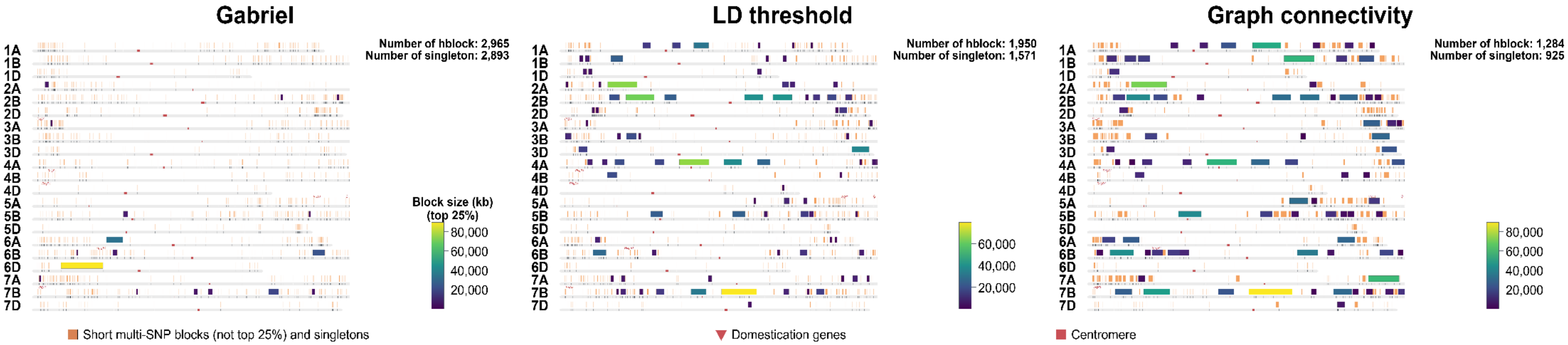


**Fig. S7.** Genome-wide haploblock distributions in the LRPB wheat breeding population. Panels show Gabriel, linear LD-threshold, and graph-connectivity results from left to right. The LD-threshold and graph core thresholds are $r^2 = 0.8$. Multi-SNP blocks in the upper quartile of the physical-span distribution are coloured by span in kb, using the scale shown for each method. Orange indicates shorter multi-SNP blocks and singletons. Selected wheat domestication genes and centromere positions are annotated. The upper-right corner of each panel gives the total output block count, including singletons, and the singleton count. Chromosome positions and the individual colour scales are specific to the displayed population and method.

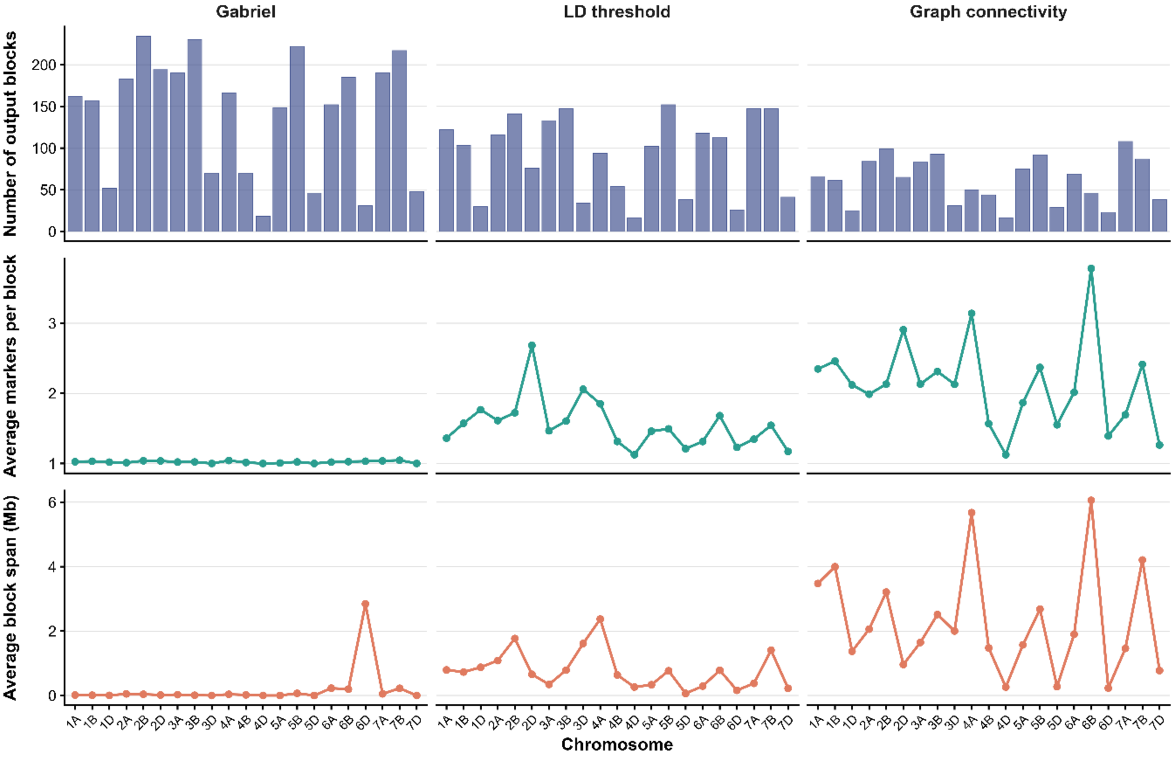


**Fig. S8.** Chromosome-level comparison of haploblock metrics in the LRPB wheat breeding population. Columns show the Gabriel, linear LD-threshold, and graph-connectivity methods. Rows show output block counts, mean marker counts per block, and mean physical block spans in Mb for the 21 chromosomes. Counts and means include singleton blocks. The LD-threshold and graph core thresholds are $r^2 = 0.8$.

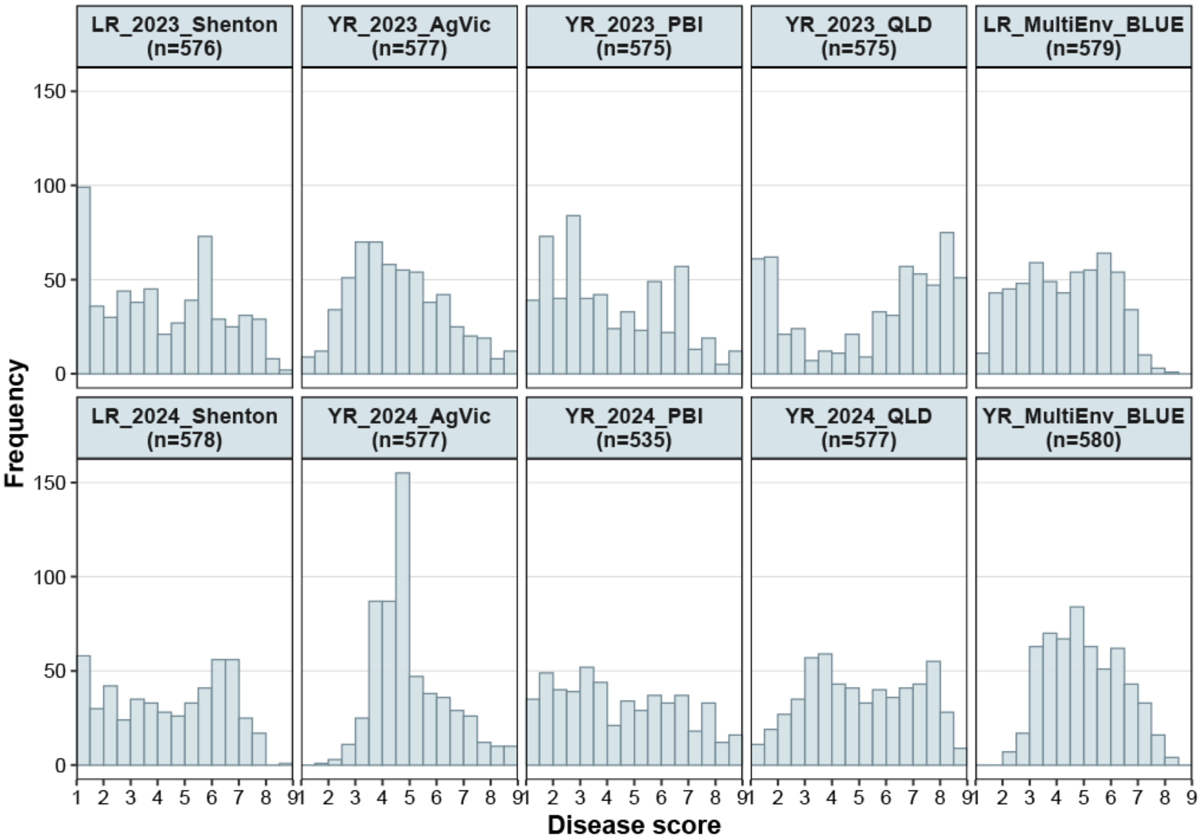


**Fig. S9.** Distributions of rust disease scores and multi-environment BLUEs in OzWheat. Histograms show leaf rust (LR) scores from Shenton in 2023 and 2024, stripe rust (YR) scores from AgVic, PBI, and QLD in 2023 and 2024, and the corresponding multi-environment best linear unbiased estimates (BLUEs). The number of accessions with available observations is indicated in each panel. Lower disease scores indicate greater resistance. Panel labels retain the location abbreviations used in the phenotypic dataset.

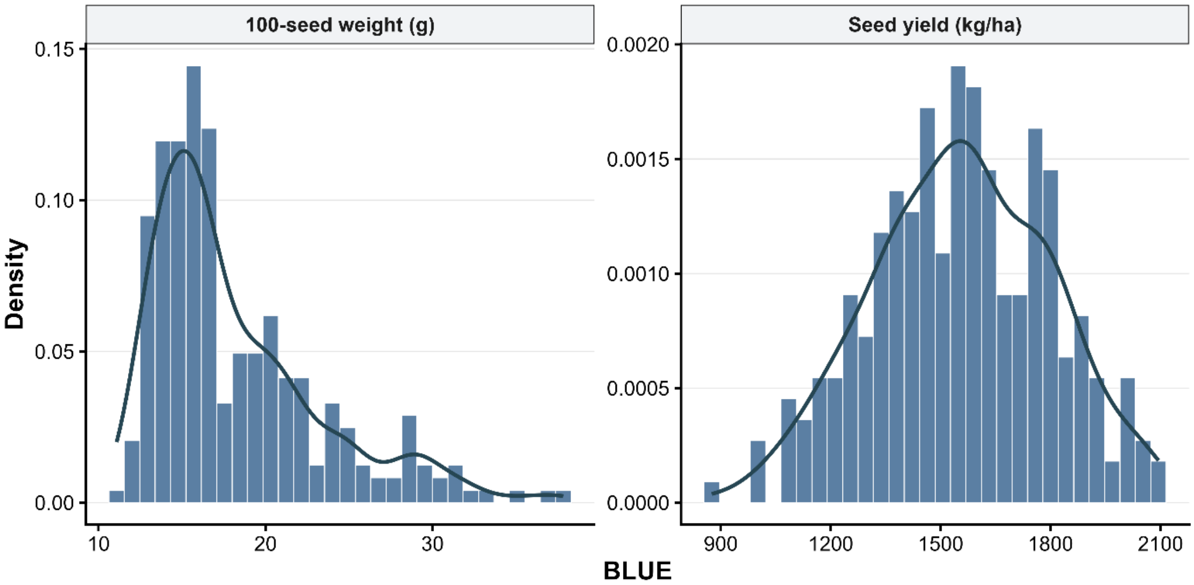


**Fig. S10.** Distributions of multi-environment BLUEs for 100-seed weight and seed yield in chickpea. Histograms and overlaid kernel-density curves show best linear unbiased estimates (BLUEs) for 100-seed weight (g; left) and seed yield (kg $ha^{-1}$; right). Histogram heights are expressed as densities.

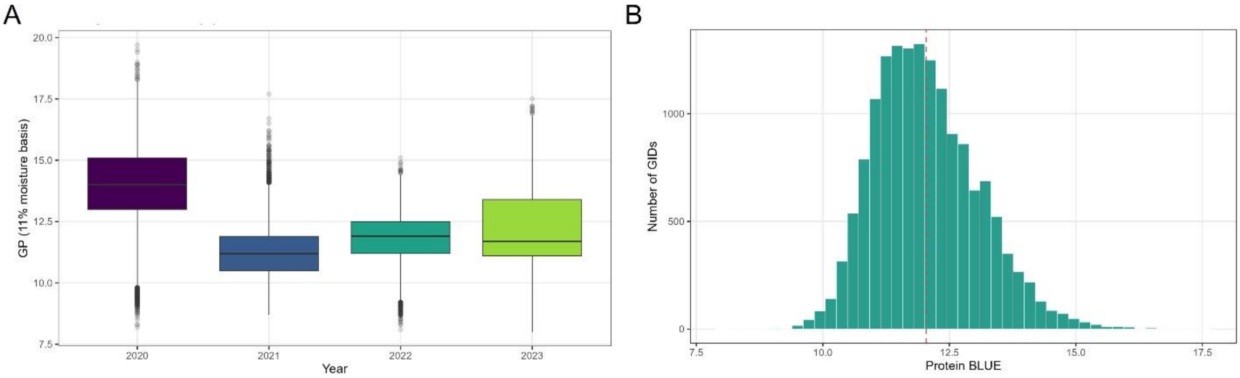


**Fig. S11.** Annual grain protein measurements and multi-environment BLUEs in the LRPB wheat breeding population. (A) Distribution of grain protein content in each year from 2020 to 2023, expressed on an 11% moisture basis. Boxes show the interquartile range, horizontal lines indicate medians, whiskers extend to observations within 1.5 times the interquartile range, and points beyond the whiskers indicate outlying observations. (B) Distribution of grain protein best linear unbiased estimates (BLUEs) across genotyped entries after multi-environment adjustment. The red dashed vertical line indicates the mean BLUE.

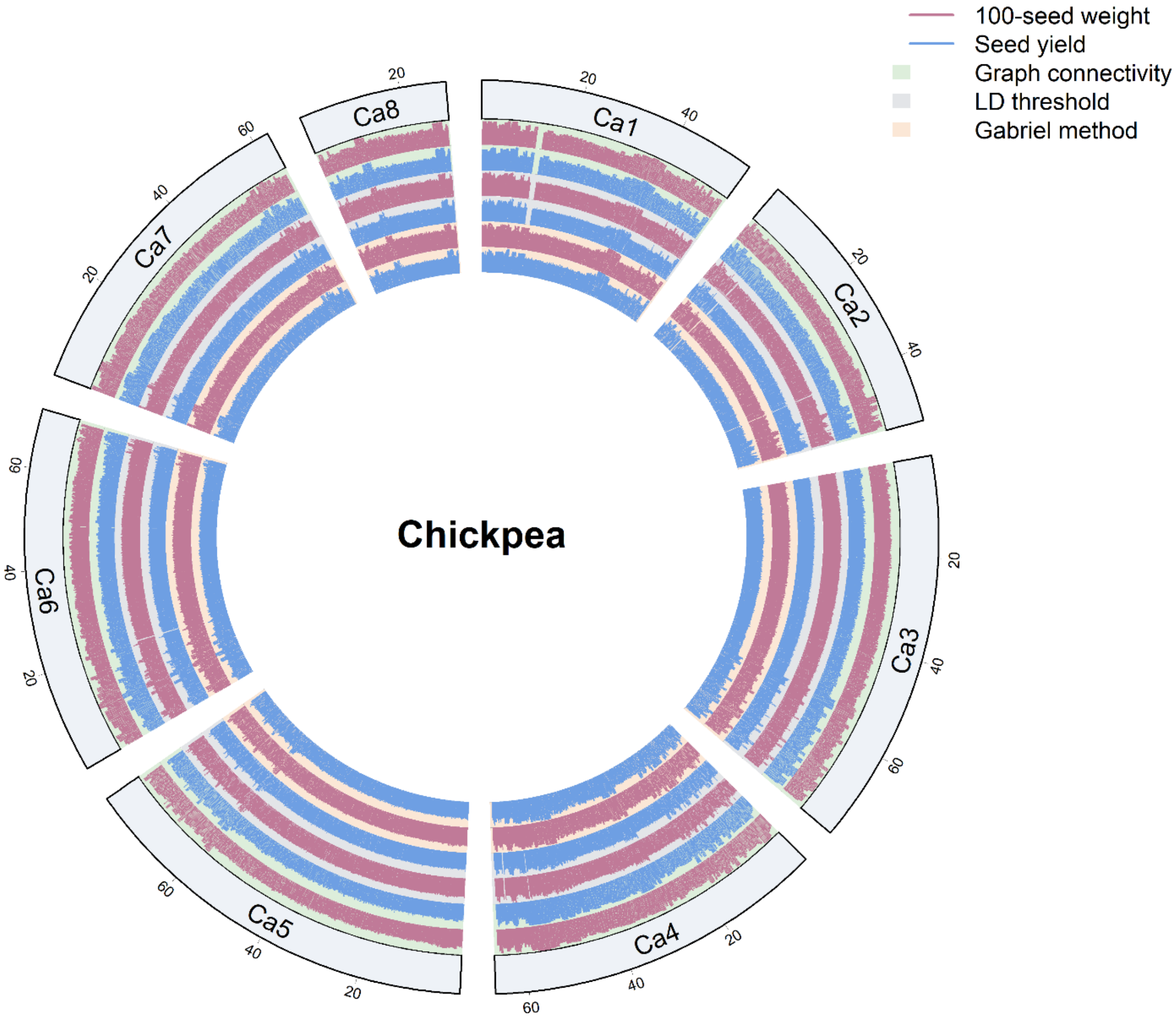


**Fig. S12.** Genome-wide profiles of scaled haploblock variance for 100-seed weight and seed yield in chickpea. The outer ring shows chromosomes and physical positions in Mb. Method tracks are arranged from outside to inside as graph connectivity, linear LD thresholding, and Gabriel, with pale green, grey, and pale orange backgrounds, respectively. Within each method, paired tracks show 100-seed weight (100SDW) in red and seed yield (SY) in blue. Step-line heights indicate the variance of estimated haplotype effects within each block, after $\log_{10}$ transformation of positive variances and scaling to 0–1 within each method-trait combination. The dense profiles are displayed in 50-kb bins using the maximum scaled variance among blocks overlapping each bin. The LD-threshold and graph core thresholds are $r^2 = 0.4$.

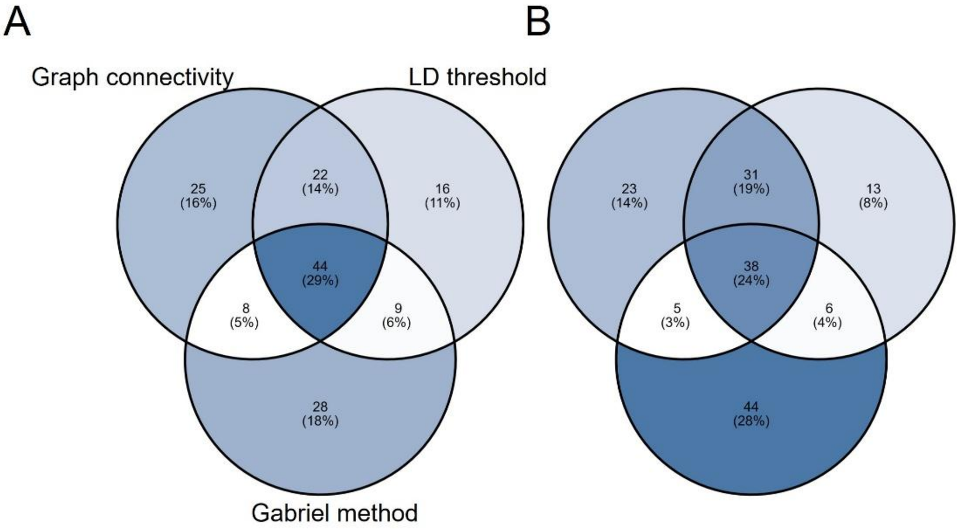



**Fig. S13.** Physical-overlap loci among the top 100 variance-ranked blocks from each method in OzWheat. (A) Leaf rust (LR). (B) Stripe rust (YR). The top 100 blocks were selected separately for each trait and blocking method. Blocks from different methods were linked when their physical intervals overlapped on the same chromosome, and directly or transitively linked blocks were grouped into a single physical locus. Venn regions show loci represented by graph connectivity, LD thresholding, Gabriel, or combinations of these methods. Numbers and percentages refer to the resulting distinct loci.

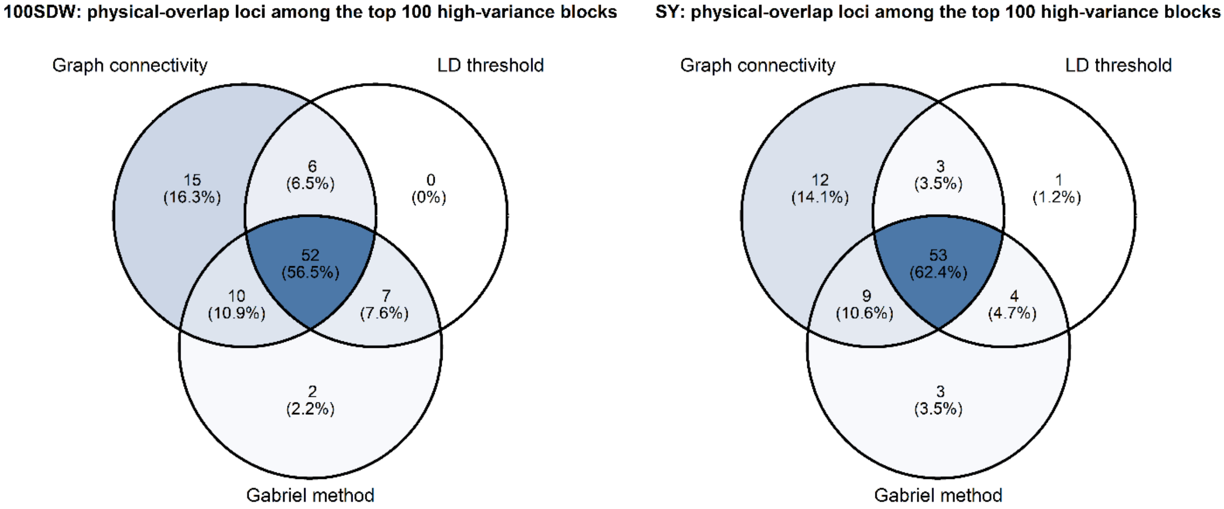


**Fig. S14.** Physical-overlap loci among the top 100 variance-ranked blocks from each method in chickpea. The left and right panels show 100-seed weight (100SDW) and seed yield (SY), respectively. For each trait, the top 100 blocks from each method were compared using inclusive physical-interval overlap on the same chromosome. Direct and transitive overlaps between methods were combined into distinct physical loci. Venn regions give the number and percentage of loci represented by each method or combination of methods; percentages are calculated from all distinct loci for the trait.

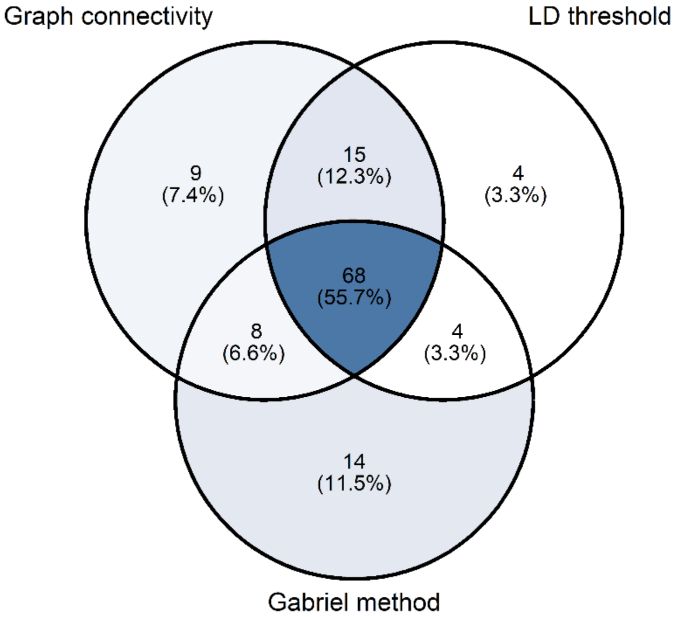


**Fig. S15.** Physical-overlap loci among the top 100 variance-ranked blocks for grain protein content in LRPB. The top 100 blocks from each of the graph-connectivity, linear LD-threshold, and Gabriel methods were compared by physical overlap on the same chromosome. Directly and transitively overlapping blocks from different methods were grouped into physical loci. Venn regions show locus counts and percentages for each method or combination.

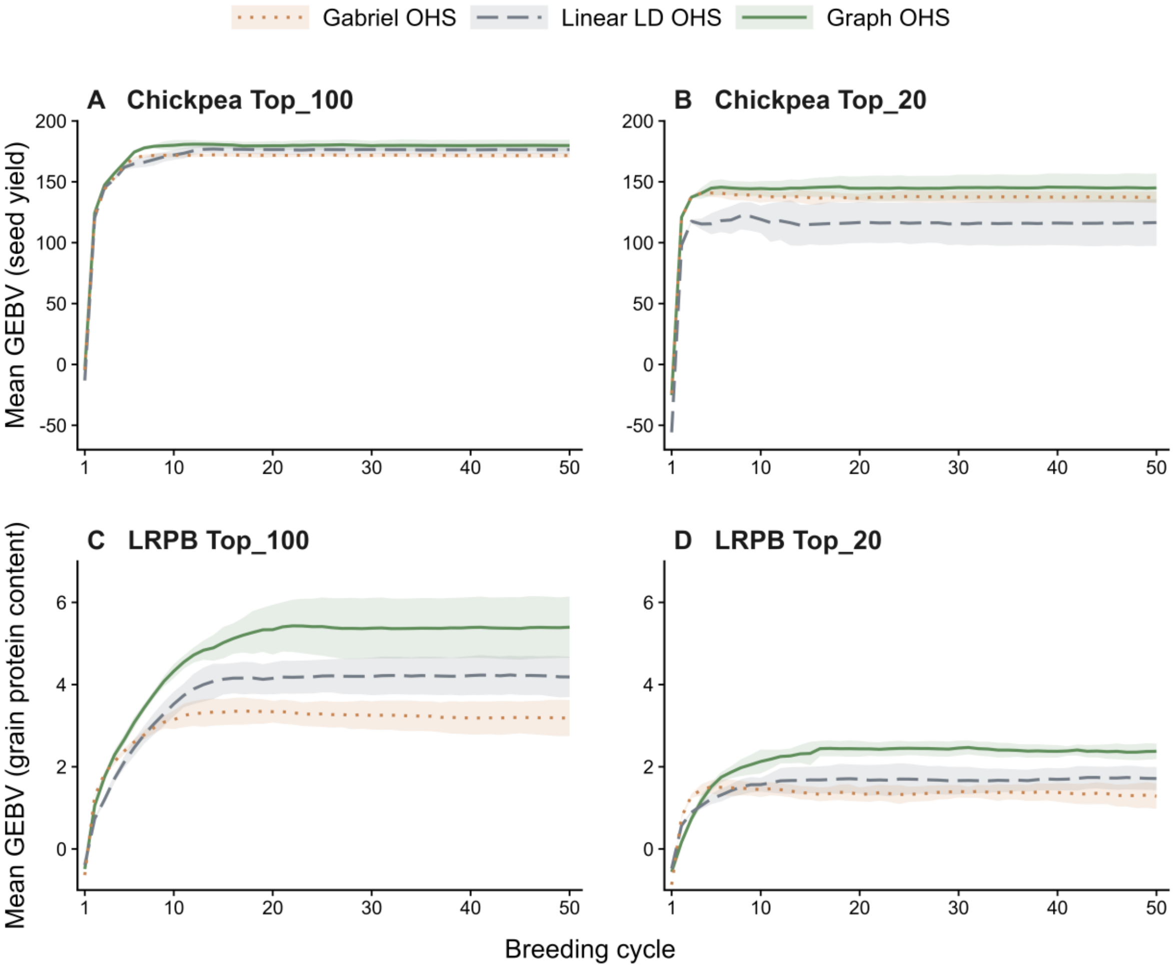


**Fig. S16.** Predicted response to haplotype-based selection for seed yield in chickpea and grain protein content in LRPB. Selection targeted the 100 (A, C; Top_100) or 20 (B, D; Top_20) highest-variance haploblocks defined by each method in chickpea (A, B) and LRPB (C, D). Orange dotted, grey dashed and green solid lines represent Gabriel blocking, linear LD thresholding and the graph method, respectively. Lines show the mean whole-genome GEBV of all F1 progeny before selection across five simulation replicates over 50 cycles. Shading denotes ± SD among replicate means. Progeny were selected on the summed local GEBV across the target haploblocks. Higher GEBV indicates greater predicted seed yield or grain protein content. GEBV, genomic estimated breeding value; SD, standard deviation.
